# Sex differences in subjective and EEG responses to LSD: associations with estradiol, progesterone, and hormonal contraception

**DOI:** 10.64898/2026.12.04.771320

**Authors:** Abigail E. Calder, Parsa Yousefi, Jan Valenta, Dino Luethi, Matthias E. Liechti, Gregor Hasler

## Abstract

Lysergic acid diethylamide (LSD) and other serotonergic psychedelics are being investigated as psychiatric treatments, but individual responses vary. Whether biological sex is a source of this variation is unclear, and previous studies have not adequately accounted for hormonal state. It is possible that endogenous 17β-estradiol (E2) and progesterone (P4), as well as hormonal contraception (HC), could impact responses to LSD. In this secondary analysis of a randomized, placebo-controlled crossover trial, we measured serum E2 and P4 before administering 100 µg LSD to 43 healthy participants (20 men, 11 naturally cycling (NC) women, 12 women taking HC). Acute LSD effects were measured with questionnaires, hourly effect ratings, and resting EEG. Women reported stronger LSD effects on the 5-Dimensional Altered States of Consciousness Rating Scale (5D-ASC), Mystical Experience Questionnaire (MEQ), and hourly ratings of ego dissolution, as well as greater broadband oscillatory power suppression during EEG. Women taking HC drove most of the sex differences. Higher P4 levels were associated with stronger responses to LSD on the 5D-ASC and MEQ. The same was true for E2 among men and NC women. Hormones were largely unrelated to hourly ratings or power suppression. Plasma LSD levels eight hours after dosing did not differ between groups. Adjusting for plasma LSD and body weight attenuated some, but not all, observed sex differences. These preliminary findings suggest that female sex, HC, and higher E2 and P4 levels may be associated with stronger LSD effects, justifying larger controlled trials investigating sex-specific predictors of psychedelic drug responses.

## Introduction

Serotonergic psychedelics, such as lysergic acid diethylamide (LSD) and psilocybin, are being investigated as treatments for depression, anxiety, and other psychiatric disorders,^1^ but individuals vary widely in both acute and long-term responses.^2, 3^ Biological sex is one possible source of variation, but its role is debated.^4^ Research investigating sex differences is complicated by both endogenous and exogenous variation in female sex hormones, notably 17β-estradiol (E2), progesterone (P4), and hormonal contraception (HC).^5^ E2, P4 and HC have been associated with altered physiological and therapeutic responses to other serotonergic drugs.^6–8^ However, whether they affect responses to psychedelics in humans has not yet been investigated.

Studies examining sex differences in responses to serotonergic psychedelics have yielded mixed results. A recent pre-print pooled analysis found that some acute effects may be stronger in women, independent of plasma drug concentrations.^9^ By contrast, a pooled analysis of LSD studies concluded that sex was not a robust predictor of subjective effects when controlling for other variables.^10^ Other studies have reported no sex differences in pharmacokinetics or acute drug effects.^11–13^ However, previous studies may have been underpowered to detect sex differences, and none adequately accounted for variation in E2, P4, or HC.^4, 14^

In naturally cycling (NC) women of reproductive age, E2 and P4 levels vary across the menstrual cycle.^15, 16^ Both hormones affect the serotonin (5-HT) system in ways which may be relevant for psychedelic drug action (see Kuypers et al. 2026 for a review).^5^ E2 and P4 may modulate the density of serotonin 2A receptors (5-HT_2A_Rs),^17, 18^ which mediate most effects of LSD,^19–21^ as well as their affinity for LSD itself.^22, 23^ E2 and P4 also have other widespread effects on the 5-HT system and can impact 5-HT synthesis, availability, and receptor expression.^24^

HC is used by more than 247 million women worldwide,^25^ either in progestin-only formulations or as combined HC (CHC) also containing estrogens, most commonly ethinyl estradiol.^26, 27^ All HC releases hormones into the bloodstream to some degree.^28–30^ HC can suppress endogenous E2 and P4, but its synthetic hormones may have different effects than their endogenous counterparts.^26, 27, 31, 32^ Whether HC mimics the effects of endogenous hormones in the brain is unclear.^33^ Overall, it is plausible that both endogenous and exogenous sex hormones could modulate the effects of serotonergic psychedelics.^5, 14, 34^

Whether subjective psychedelic effects vary with hormone exposure is relevant for optimizing psychedelic dosing in women, who suffer from mood disorders more frequently than men.^8, 35^ Additionally, investigations of sex-specific psychedelic effects via neuroimaging are largely absent from the literature. Studies combining subjective measures with neural markers of drug effects would show whether differences in self-reported effects are accompanied by differences in brain activity. Broadband suppression of oscillatory power during resting state electroencephalography (EEG) is a reliable biomarker of acute psychedelic effects which can be used for this purpose.^36^

Here, we present a secondary analysis of a randomized controlled trial of LSD in 43 healthy subjects (23 women). We analyze sex differences in acute LSD effects, including subjective effects, oscillatory power suppression, and plasma LSD levels eight hours after dosing. We additionally investigate the role of HC and associations between acute LSD effects and serum E2 and P4 before dosing.

## Methods

### Design and participants

This report describes a secondary analysis from a randomized controlled crossover trial comparing 100 µg (base-equivalent) LSD with placebo in 43 healthy subjects aged 21–55 years.^37^ Exclusion criteria included pregnancy or breastfeeding and any chronic or severe psychiatric or physical illnesses, including endocrine disorders. All participants provided written informed consent. The study was approved by the Bern Cantonal Ethical Committee (BASEC-No. 2021-01322), registered on ClinicalTrials.gov (NCT05177419) and conducted in accordance with the Declaration of Helsinki.

### Study procedures

Participants completed two double-blind dosing sessions (LSD and placebo) in randomized, counterbalanced order with > 4 weeks in between (for full study procedures see Calder et al., 2026^37^). This analysis focuses on acute drug effects from the LSD dosing day. Eligibility, age, weight, and use of HC were assessed at screening and confirmed again on the dosing days. On the morning of the dosing day, female participants gave a menstrual history, and pregnancy was excluded with a urine test. Women who reported regular HC use specified which formulation (progestin-only or CHC) and route of administration (e.g. pill, intrauterine device (IUD), vaginal ring). Women in any phase of menopause (n = 1) were excluded from this analysis. A serum sample was collected approximately 30 minutes before drug administration for quantification of E2 and P4.

LSD was administered orally at 9:00 AM. Once per hour for 8 hours after administration, participants verbally reported the subjective intensity of four drug effects on a scale from 0–100: overall drug effects, good drug effects, bad drug effects, and ego dissolution. Resting state, eyes closed EEG was recorded approximately six hours after dosing. One plasma sample was obtained 8 hours after dosing for quantification of LSD. Once drug effects subsided, participants completed the 5-Dimensional Altered States of Consciousness Rating Scale (5D-ASC)^38^ and Mystical Experience Questionnaire (MEQ)^39, 40^ as standardized measures of subjective drug effects. Both were scored as a percentage of the scale maximum.^39, 40^

### Hormone and LSD quantification

Serum samples were collected using rapid serum tubes and allowed to clot for five minutes. Samples were centrifuged for 10 minutes at 3000 RPM and serum was extracted and frozen at −80 °C until analysis. E2 and P4 were quantified using electrochemiluminescence immunoassays (Elecsys Estradiol III and Elecsys Progesterone III) on a cobas e 801 analyzer (Roche Diagnostics, Mannheim, Germany). The E2 assay had a lower limit of detection (LoD) of 18.4 pmol/l and a lower limit of quantification (LoQ) of 91.8 pmol/l; the coefficient of variation (CV) at 68.6 pmol/l was 12.3%. The P4 assay had a LoD of 0.159 nmol/l and a LoQ of 0.636 nmol/l with a CV of 43.9% at 0.172 nmol/l. Cross-reactivity with ethinyl estradiol (E2 assay) and with the progestins tested (P4 assay) was below 0.3%, meaning hormones from HC were not quantified.

Plasma samples were collected in EDTA tubes 8 hours after dosing. Samples were centrifuged for 10 minutes at 3000 RPM and plasma was extracted and frozen at −80 °C until analysis. LSD and its main metabolite, 2-oxo-3-hydroxy-LSD (O-H-LSD), were quantified with high-performance liquid chromatography-tandem mass spectrometry using a previously reported method.^11, 41^

### EEG recording and pre-processing

Eyes-closed resting-state EEG was recorded from 32 actively shielded gel electrodes in 10–20 positions (actiCAP slim EEG system with LiveAmp amplifier, Brain Products GmbH, Germany). Signals were recorded for 190 seconds at 1000 Hz with impedances below 25 kΩ. Participants were instructed to sit still and upright to avoid dozing.

Pre-processing was done offline using EEGLAB (Version 2025.0.0)^42^ and a customized RELAX pipeline (Version 2.0.1).^43^ FIR high-pass filtering was applied at 1 Hz, followed by a notch filter at 47–53 Hz. Data were then downsampled to 500 Hz. Flat or noisy channels were removed with PREP^44^ and periods with extreme artefacts were identified. Three rounds of multi-channel Wiener filters were used to clean blinks, muscle artefacts, then slow drift.^45^ Data were then low-pass filtered at 80 Hz, extreme periods were deleted, and data were re-referenced to the average. Remaining eye movement and muscle artefacts were reduced with wavelet-enhanced independent component analysis,^46^ using PICARD^47^ for decomposition and ICLabel^48^ for classification. Removed channels were interpolated with spherical splines and recordings were inspected visually to evaluate cleaning quality.

Cleaned data were segmented into non-overlapping two-second epochs, giving a median of 86 epochs per session (minimum 73). Power spectral densities were estimated for each channel using Welch’s method with a Hann window, averaging the periodograms of all epochs within a recording session. The aperiodic component was estimated with SpecParam^49^ in fixed mode over 1–45 Hz, separately for each channel and session, then subtracted from the log10-transformed spectrum. Oscillatory power was calculated as the mean of the periodic (aperiodic removed) log10 spectrum within broadband (1–30 Hz), delta (1–4 Hz), theta (4–8 Hz), alpha (8–13 Hz) and beta (13–30 Hz) frequency bands, then averaged across all channels to give global oscillatory power as a biomarker of acute LSD effects.

### Statistical analysis

Statistical analyses were conducted using R (Version 4.5.2).^50^ Group differences in outcomes between men, NC women, and women taking HC were analyzed using linear models with fixed effects for group. Hormone associations were tested by regressing each outcome onto hormone concentration (natural log transformed), group, and their interaction, for E2 and P4 separately. Tests were two-tailed at α = .05. Group was sum-to-zero coded with the hormone main effect estimated by averaging the three within-group slopes from the interaction model. Models were fit using ordinary least squares and inferences were based on HC3 heteroskedasticity-robust standard errors.^51^ As a repeated measure, hourly ratings were analyzed using linear mixed effects models^52^ with random intercepts per participant and fixed effects for group, timepoint, and their interaction, estimated using restricted maximum likelihood with Satterthwaite denominator degrees of freedom,^53^ with contrasts for each timepoint. In hormone models, hourly ratings were summarized as the area under the curve (AUC) from 0 to 8 h, calculated using the trapezoidal method. Omnibus effects were calculated using type III F tests.^54^ Group contrasts were calculated using estimated marginal means^55^ and defined *a priori* to include all three pairwise comparisons and an additional contrast for men vs. women. Effect sizes were Hedges’ *g* with small sample correction for contrasts, partial eta squared for omnibus hormone effects, and r = t/√(t² + df) for slopes. For statistically significant outcomes, separate adjusted models were fit to control for the possible confounders of body weight and plasma LSD. Hormone models with significant main effects interactions were also adjusted for body weight.

Hormone values below the LoD occurred for 2 of 39 usable E2 samples (5.1%) and 3 of 39 usable P4 samples (7.7%). We replaced each non-detect with LoD/√2 in the main models. For significant outcomes, we additionally included sensitivity analyses refitting models with the alternative substitution rules LoD and LoD/2.^56^ Otherwise, we analyzed complete cases.

EEG analyses included 35 participants with usable recordings from both LSD and placebo sessions after excluding those whose HC status changed between sessions (n = 2), opt-outs due to acute drug effects (n = 3), and unusable recordings due to equipment malfunction (n = 3). LSD effects on oscillatory power were tested using linear mixed models with drug as a fixed effect and a random intercept per participant, with Satterthwaite degrees of freedom and Cohen’s *d_z_* as the effect size. LSD-induced suppression was calculated per participant and band as LSD – placebo log_10_ oscillatory power.

Because this was a secondary analysis of outcomes with a high degree of conceptual overlap, we did not adjust for multiple comparisons, which can be overly conservative under those circumstances.^57, 58^ To limit the number of tests, contrasts and within-group slopes were computed only when the corresponding interaction effect was significant. Analyses of 5D-ASC subscales were likewise gated by a corresponding significant effect on the 5D-ASC total, and exploratory band-specific analyses of oscillatory power were gated by a corresponding significant effect on broadband oscillatory power. Leave-one-out sensitivity analyses were planned for significant outcomes with influential cases (Cook’s distance ≥ median of the model’s F distribution), but no cases met this criterion.

## Results

### Sample characteristics

Forty-three participants were analyzed (11 NC women, 12 women taking HC, 20 men; Table 1). Consistent with hormonal suppression in the HC group, serum E2 and P4 levels were significantly higher in NC women than in men and in women taking HC (Table S1, Figure S1).

**Table 1.** Sample characteristics. Data are shown as mean (SD) or n. Group differences were tested using linear models with group as the only predictor. Cycle phase is reported for descriptive purposes only and was calculated from self-reported cycle length and the date of last menstruation, assuming a luteal phase of 14 days before the next expected menstruation. BMI = body mass index, HC = hormonal contraception, IUD = intrauterine device, NC = naturally cycling. N = 43.

|  | Men | NC women | HC women | *p* |
|---|---|---|---|---|
| n | 20 | 11 | 12 |  |
| Demographics |  |  |  |  |
| Age, years | 29.9 (8.8) | 29.9 (8.4) | 29.6 (6.5) | .993 |
| Weight, kg | 75.5 (8.4) | 58.2 (6.5) | 61.6 (9.1) | <.001*** |
| Height, cm | 181.3 (6.8) | 168.6 (8.9) | 165.9 (7.1) | <.001*** |
| BMI, kg/m<sup>2</sup> | 23.0 (2.1) | 20.5 (1.6) | 22.3 (2.3) | .004** |
| Education, years | 17.4 (2.4) | 18.5 (2.7) | 19.0 (2.7) | .240 |
| Hormonal contraceptive preparation, n |  |  |  |  |
| Combined pill |  |  | 6 |  |
| Combined vaginal ring |  |  | 1 |  |
| Progestin-only pill |  |  | 3 |  |
| Progestin-only implant |  |  | 1 |  |
| Progestin-only IUD |  |  | 1 |  |
| Cycle phase on LSD dosing day, n |  |  |  |  |
| Follicular |  | 5 |  |  |
| Luteal |  | 6 |  |  |

### Subjective LSD effects

LSD produced typical subjective effects as measured by the MEQ, 5D-ASC, and hourly ratings, reported elsewhere.^37^ MEQ scores differed between groups (F(2, 40) = 3.98, R² = .16, *p* = .027) and were higher in women (β = 16.5, t(40) = 2.62, g = 0.83, *p* = .012) and NC women (β = 18.9, t(40) = 2.79, g = 0.91, *p* = .008) than in men (Table S2, Figure S2). Total 5D-ASC scores also differed between groups (F(2, 40) = 4.21, R² = .15, *p* = .022) and were higher in women (β = 13.8, t(40) = 2.34, g = 0.74, *p* = .024) and women taking HC (β = 17.4, t(40) = 2.90, g = 0.95, *p* = .006) than in men (Table S3, Figure 1A). Oceanic Boundlessness and Vigilance Reduction followed this pattern, while the other three subscales showed no group effects (Table S4, Figure 1B–F).

**Figure 1.**
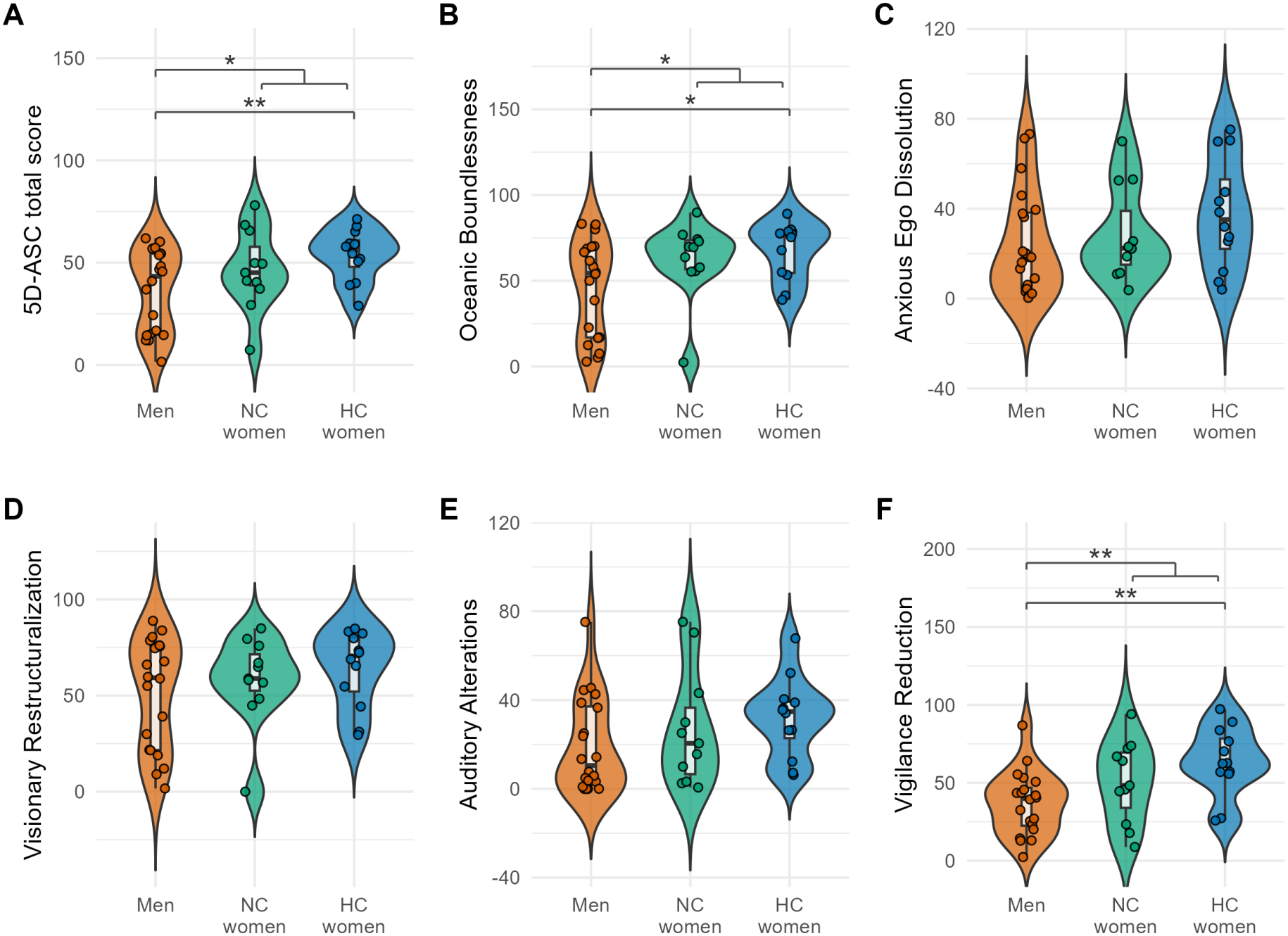
Group differences in 5D-ASC total and subscale scores. Panels show 5D-ASC total score (A), Oceanic Boundlessness (B), Anxious Ego Dissolution (C), Visionary Restructuralization (D), Auditory Alterations (E) and Vigilance Reduction (F) in men, NC women and HC women. Boxes show median and interquartile range. Brackets show significant post-hoc contrasts. 5D-ASC = 5-Dimensional Altered States of Consciousness Rating Scale; HC = hormonal contraception; NC = naturally cycling. N = 43 (20 men, 11 NC women, 12 HC women). *p < .05, **p < .01, ***p < .001.

Hourly drug effect ratings showed significant group × time interactions for any drug effect (F(14, 277) = 1.76, *p* = .044), ego dissolution (F(14, 275) = 2.28, *p* = .006), and good drug effect (F(14, 275) = 1.79, *p* = .040), but not bad drug effect (Table S5, Figure 2). No post-hoc contrast for any drug effect was significant. At hour 2, good drug effects were stronger in women (β = 17.2, t(133.1) = 2.13, g = 0.74, *p* = .035) and in NC women (β = 21.1, t(133.1) = 2.13, g = 0.87, *p* = .035) than in men. Women overall, as well as women taking HC, reported stronger ego dissolution than men at hours 1–3 (Figure 2B). At hour 4, women taking HC reported stronger ego dissolution than NC women (β = 23.8, t(141.9) = 2.10, g = 0.66, *p* = .038).

**Figure 2.**
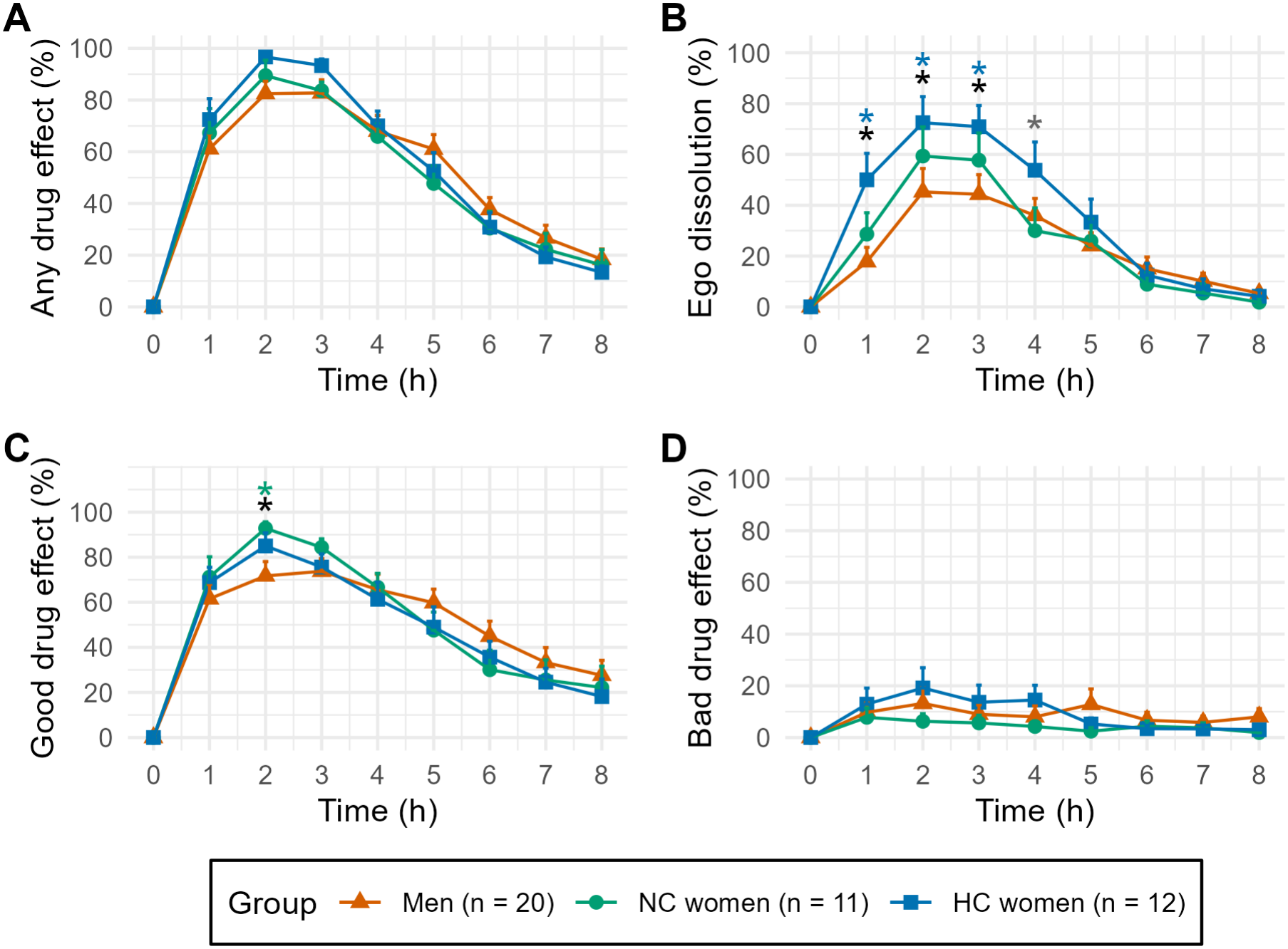
Hourly drug effect ratings over time by group. Panels show mean ratings of any drug effect (A), ego dissolution (B), good drug effect (C) and bad drug effect (D) up to 8 h after dosing in men, NC women and HC women. Error bars show SEM. Asterisks show significant post-hoc contrasts at each hour with color indicating the contrast (black, women − men; green, NC women − men; blue, HC women − men; grey, HC women − NC women). HC = hormonal contraception; NC = naturally cycling. N = 43. *p < .05.

### Relationship to hormones

Both E2 (F(1, 33) = 13.54, ηp² = .29, *p* < .001; Table S6) and P4 (F(1, 33) = 4.80, ηp² = .13, *p* = .036; Table S7) were positively associated with MEQ scores, with a significant group interaction for E2 (F(2, 33) = 6.91, ηp² = .30, *p* = .003; Figure 3). Within groups, E2 was positively associated with MEQ scores in NC women (b = 16.7, t(33) = 2.37, r = .38, *p* = .024) and men (b = 48.8, t(33) = 3.13, r = .48, *p* = .004) but not women taking HC (b = −1.2, t(33) = −0.36, r = −.06, p = .720).

**Figure 3.**
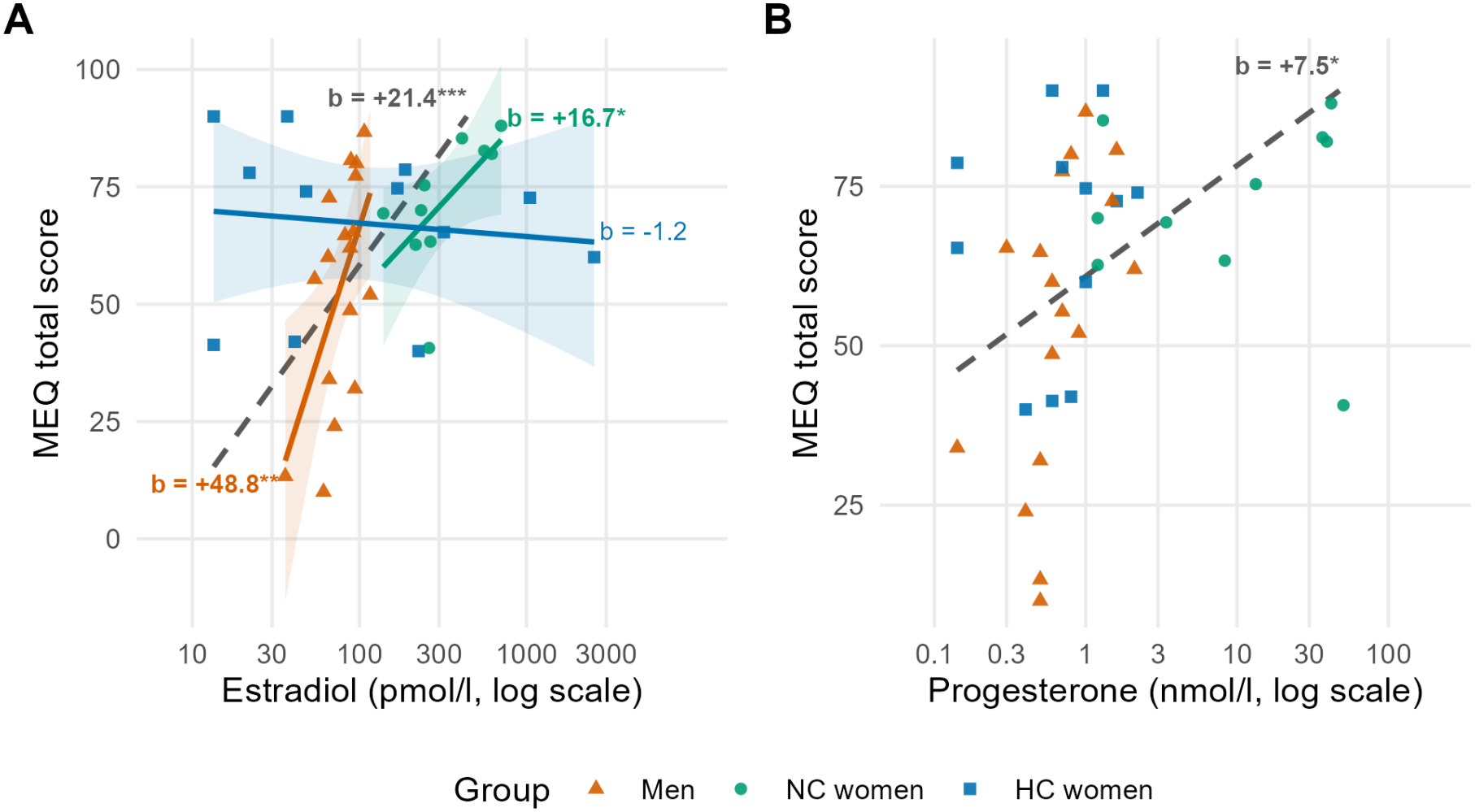
Relationship between MEQ total scores and serum estradiol (A) and progesterone (B) before dosing. Dashed lines shows the main effect of each hormone with its slope (b). Where the hormone × group interaction was signficant (A), lines show linear fits within each group with 95% confidence bands and labels show within-group slopes (b). MEQ = Mystical Experience Questionnaire; HC = hormonal contraception; NC = naturally cycling. N = 39 (17 men, 10 NC women, 12 HC women). *p < .05, **p < .01, ***p < .001.

Total 5D-ASC scores were positively related to E2 (F(1, 33) = 8.50, ηp² = .20, *p* = .006), with a significant group interaction (F(2, 33) = 3.90, ηp² = .19, *p* = .030; Table S8, Figure 4A). E2 predicted 5D-ASC scores in men (b = 38.3, t(33) = 2.34, r = .38, *p* = .026), with a trend-level association in NC women (b = 28.3, t(33) = 1.75, r = .29, *p* = .089) and none in women taking HC (b = 0.9, t(33) = 0.38, r = .07, *p* = .705). P4 positively predicted 5D-ASC total scores (F(1, 33) = 11.03, ηp² = .25, *p* = .002) without a significant group interaction (Table S9, Figure 4B). E2 was associated with Oceanic Boundlessness, Visionary Restructuralization, and Auditory Alterations, with the first two driven by men (Table S10, Figure S3). P4 was significantly associated with scores on all subscales except Vigilance Reduction, without group interactions (Table S11, Figure S4).

**Figure 4.**
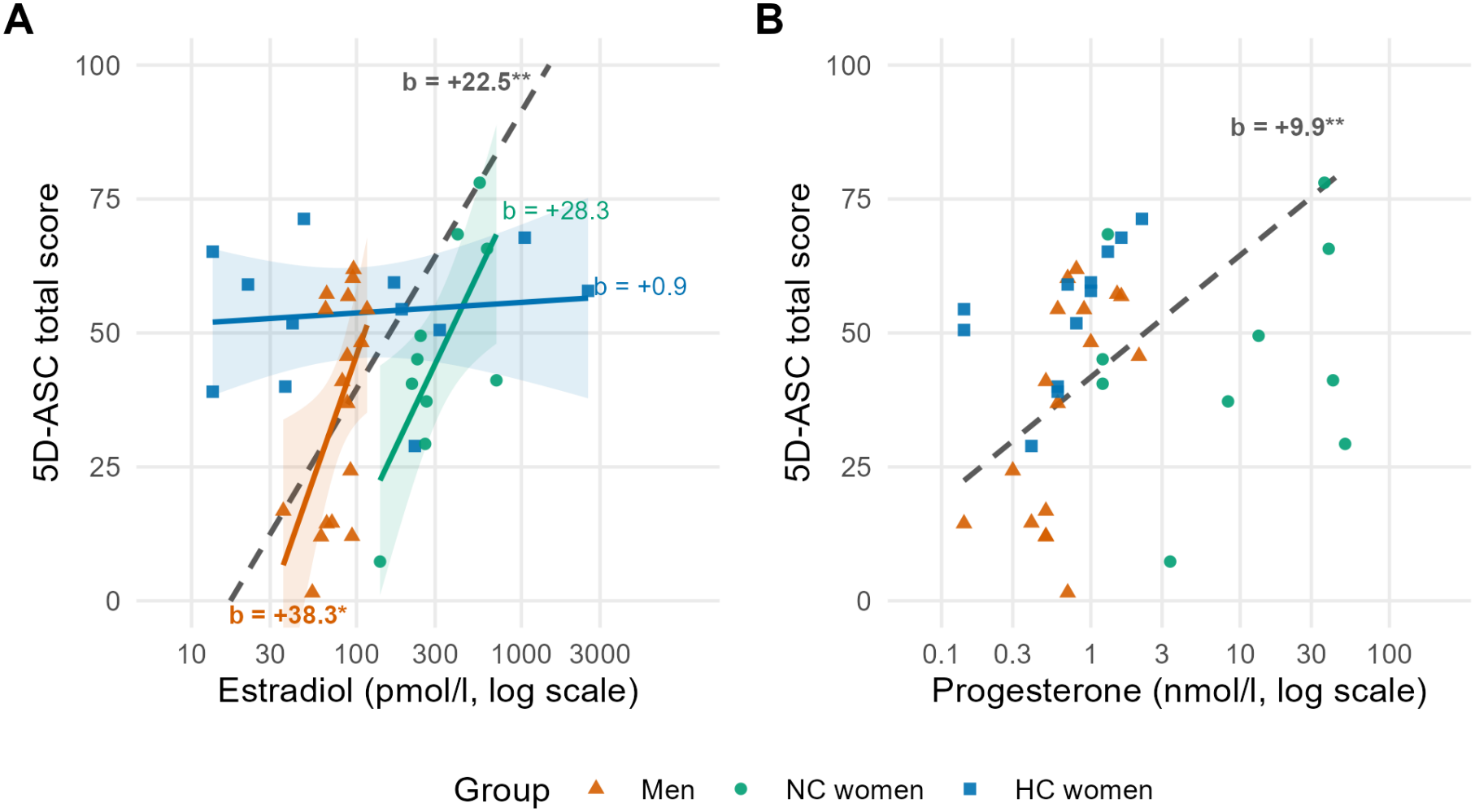
Relationship between 5D-ASC total scores and serum estradiol (A) and progesterone (B) before dosing. Dashed lines show main effect of each hormone with its slope (b). Where the hormone × group interaction was significant (A), lines show linear fits within each group with 95% confidence bands and labels show within-group slopes (b). 5D-ASC = 5-Dimensional Altered States of Consciousness Rating Scale; HC = hormonal contraception; NC = naturally cycling. N = 39 (17 men, 10 NC women, 12 HC women). *p < .05, **p < .01, ***p < .001.

Of the hourly drug effect ratings, only good effect showed an association with E2 (F(1, 31) = 4.33, b = 103.8, ηp² = .12, *p* = .046; Table S12). None were associated with P4 (Table S13).

### Oscillatory power suppression

Compared to placebo, LSD suppressed oscillatory power in all analyzed frequency bands (Table S14, Figure S5). Broadband power suppression differed significantly between groups (F(2, 32) = 4.20, R² = .23, *p* = .024), with women showing greater suppression than men (β = −0.082, t(32) = −2.05, g = −0.68, *p* = .049) and women taking HC showing greater suppression than both men (β = −0.137, t(32) = −2.83, g = −1.17, *p* = .008) and NC women (β = −0.110, t(32) = −2.10, g = −0.95, *p* = .043; Figure 5, Table S15). Furthermore, women taking HC showed greater power suppression than men in the theta (β = −0.182, t(32) = −2.23, g = −0.96, *p* = .033) and beta bands (β = −0.106, t(32) = −2.19, g = −0.86, *p* = .036), as well as greater suppression than NC women in the beta band (β = −0.111, t(32) = −2.44, g = −1.10, *p* = .020). Delta and alpha suppression did not differ between groups. Broadband power suppression was unrelated to E2 (F(1, 25) = 0.08, ηp² = .00, *p* = .782) or P4 (F(1, 25) = 2.57, ηp² = .09, *p* = .121; Table S16).

**Figure 5.**
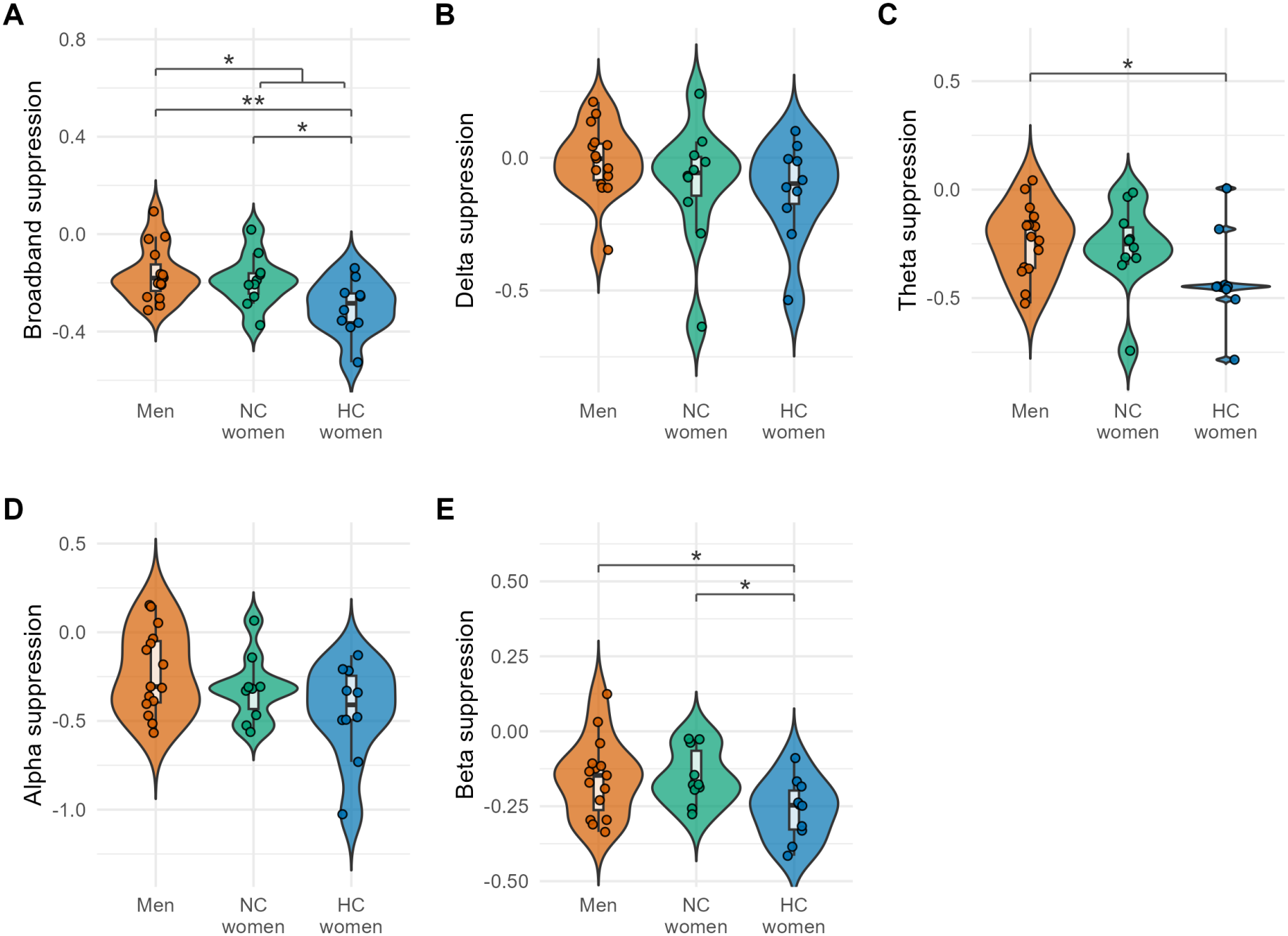
Group differences in LSD-induced suppression of global oscillatory power. Suppression of broadband (A), delta (B), theta (C), alpha (D) and beta (E) power in men, NC women and HC women. Lower values indicate greater power suppression. Boxes show median and interquartile range. Brackets show significant post-hoc contrasts. HC = hormonal contraception; NC = naturally cycling. N = 35 (15 men, 10 NC women, 10 HC women). *p < .05, **p < .01, ***p < .001.

### Plasma LSD

Average plasma LSD levels were 680 (SD: 383) pg/ml eight hours after dosing. Plasma LSD in the HC group was 40% higher than in men and 34% higher than in NC women (Table S17; Figure S6), but this was not significant (F(2, 34) = 0.86, R² = .07, *p* = .433), nor were there differences in the O-H-LSD : LSD ratio (F(2, 34) = 0.34, R² = .02, *p* = .712; Table S17). Plasma LSD was not predicted by E2 (Table S18) or P4 (Table S19). After adjusting for plasma LSD in the subsample with complete data (n = 37), effect sizes for subjective effects were unchanged or slightly larger (−.05 ≤ Δ|g| ≤ .11) and effects sizes for oscillatory power suppression were slightly reduced (Δ|g| ≤ .06; Table S20).

### Body weight

After adjusting for body weight, effect sizes for group differences in MEQ scores, ego dissolution, and broadband and beta power suppression were unchanged or slightly larger (Table S21). For 5D-ASC scores, good drug effect, and theta power suppression, contrasts with men were greatly reduced (|g| reduced by .28 to .42, effects no longer significant). Hormone associations were essentially unchanged (Δ|g| ≤ .04; Table S22).

## Discussion

In this secondary analysis of a randomized controlled trial of 100 µg LSD, women showed higher MEQ and 5D-ASC scores than men, stronger hourly ratings of ego dissolution, and greater oscillatory power suppression during resting EEG. Sex differences were most often but not always driven by women taking HC. Plasma LSD levels eight hours after dosing did not differ significantly between groups. Higher serum P4 before dosing was associated with higher MEQ and 5D-ASC scores, as was serum E2 in men and NC women. Hormones were largely unrelated to hourly effect ratings and power suppression.

Given the small sample, particularly for the two subgroups of women, we regard our findings as hypothesis generating rather than conclusive. Nevertheless, two patterns recurred across outcomes. Women showed stronger subjective and electrophysiological LSD effects than men, particularly for women taking HC. Separately, higher endogenous E2 and P4 were associated with stronger subjective effects within groups, except for E2 in women taking HC. Though not perfectly consistent, these observations advance the hypothesis that female sex, HC use, and greater exposure to E2 and P4 may each be associated with stronger LSD effects.

Sex differences in subjective effects were moderately large, with women scoring 31% higher than men on the MEQ (*g* = 0.83) and 38% higher on the 5D-ASC (*g* = 0.74); group explained 15–16% of the variance in scores. Effects on hourly ratings were strongest for ego dissolution, which also had a broader range than any and good drug effect (which show ceiling effects) and bad drug effect (with a floor effect) and may thus have been more sensitive to group differences. Previous findings on sex differences in subjective psychedelic effects are mixed. A preprint pooled analysis of controlled studies with LSD, psilocybin, and 2C-B in healthy subjects found that some effects were stronger in women, including good drug effects and the Vigilance Reduction and Anxious Ego Dissolution 5D-ASC subscales.^9^ However, several studies of acute psilocybin effects in healthy volunteers have failed to find sex differences,^13, 59, 60^ and a pooled analysis of LSD studies concluded that sex was not a robust predictor of subjective effects when modeled alongside 18 other variables, including weight and dose.^10^ In rodents, a recent review^61^ concluded that psychedelic drug effects tend to be stronger in females,^62–64^ though not all studies find reliable sex effects.^65, 66^

Why might sex differences appear in some studies and not others? Previous studies of psychedelics have not accounted for variation in hormonal state or HC.^5^ Additionally, previous LSD studies may have been underpowered to detect sex differences with 8–14 participants per sex.^67–69^ A larger pooled analysis of LSD studies (N = 213, 108 women) also did not identify sex as a predictor of response but included it alongside 18 other variables in regression models.^10^ As those authors and others have noted, dose, mental state, and setting are important predictors of psychedelic responses which likely matter more than biological sex.^4, 10^ However, sex may still explain a non-trivial amount of variance or interact with other variables, for example stress during the psychedelic experience,^63^ and thus deserves further investigation.

We found no sex differences in plasma LSD. Plasma LSD at eight hours was similar to previous studies using the same dose and timepoint,^11^ and previous studies of LSD have also reported no sex differences in pharmacokinetic parameters.^9, 11, 12^ Though it was notable that the HC group had both the strongest overall subjective effects and the highest plasma LSD levels, adjusting for plasma LSD did not meaningfully reduce the size of the observed sex effects.

In this sample, men received about 21% less LSD per kg than women. Adjusting for body weight reduced group effects for the 5D-ASC, good drug effect, and theta power suppression. It did not change effects on the MEQ, ego dissolution, or broadband or beta power suppression, nor did it change associations between hormone levels and subjective effects. Previous studies have concluded that body weight does not significantly predict LSD effects.^10, 68^ Additionally, because weight differed strongly by sex, adjusting for it potentially removed other sex-related variance. Overall, we can neither conclude that weight differences explained the sex differences we observed nor rule it out as a contributing factor.

Our data raise the possibility that HC could influence responses to LSD. Women taking HC drove the sex differences for the 5D-ASC, ego dissolution, and power suppression. On the other hand, NC women drove sex differences for the MEQ and good drug effects. Differences between the two groups of women were only statistically significant for ego dissolution at hour four and for broadband and beta power suppression, with HC associated with stronger LSD effects. Why HC might be associated with stronger LSD effects is unclear. It is unlikely to reflect endogenous E2 or P4 (see below), but HC contains synthetic estrogens and progestins that our assays did not quantify and that may act differently from their endogenous counterparts. HC is not consistently associated with altered 5-HT_2A_R binding.^23, 70^ Ethinyl estradiol^26^ may reduce serotonergic tone,^32^ and baseline 5-HT availability may correlate negatively with psychedelic drug effects.^71, 72^ HC may also have various other neuromodulatory effects^32^ and affect stress responses^73, 74^ and emotional processing,^75, 76^ all of which could impact psychedelic drug effects.^5^ Larger studies controlling for the effects of different HC formulations are needed to corroborate our findings and test potential mechanisms.

A strength of this study is the inclusion of oscillatory power suppression as an electrophysiological marker of acute LSD effects.^36^ LSD suppressed oscillatory power, consistent with previous research.^77^ Women, particularly those taking HC, showed greater broadband oscillatory power suppression than men, offering physiological evidence for group differences in subjective LSD effects. This effect was also visible in theta and beta suppression, with a trend-level effect in alpha suppression, thought to be a particularly robust marker of psychedelic drug effects.^36^ Unlike subjective effects, however, power suppression was largely unrelated to E2 or P4, suggesting that subjective and neurophysiological sex differences may have different underlying mechanisms.

This study was the first to report positive associations between E2 and P4 and subjective psychedelic effects in humans. For E2, associations were clearest in men but also visible in the smaller group of NC women at medium to large effect sizes (*r* = .23–.38),^78^ though this was only statistically significant for the MEQ. There was no association in women taking HC, whose E2 and P4 levels were suppressed compared to NC women. The relatively strong LSD effects in the HC group thus appear independent of endogenous E2 and P4.

Others have hypothesized that NC women could experience stronger psychedelic effects when E2 levels are high, consistent with our findings.^14, 61, 79^ One possible explanation involves potential effects of E2 on 5-HT_2A_R expression and binding. E2 treatment is associated with greater cortical 5-HT_2A_R density in ovariectomized animals,^80, 81^ and hormone replacement therapy (HRT) with E2 and P4 increases 5-HT_2A_R binding potential in post-menopausal women.^17, 18, 82^ In NC women, platelet 5-HT_2A_R affinity for [^3^H]-LSD correlates positively with E2 and P4 levels, particularly in the mid-luteal phase.^22^ On the other hand, one positron emission tomography (PET) study found no effect of endogenous E2 on 5-HT_2A_R binding potential amongst women in the early follicular phase or menopause.^83^ Taken together, previous research points to possible hormonal modulation of 5-HT_2A_R as one plausible explanation for our findings.

Beyond 5-HT_2A_R, both E2 and P4 have been associated with reduced activity at inhibitory 5-HT_1A_ autoreceptors.^24, 33, 34^ Greater activation of 5-HT_1A_Rs may dampen psychedelic drug effects.^84–86^ However, women in the early follicular phase and menopause show a positive correlation between E2 and 5-HT_1A_R binding,^83^ and the net impact of varying hormonal effects on the 5-HT system is not yet clear. E2 and P4 also have other wide-ranging effects with possible implications for psychedelic drug action, including effects on GABAergic and neuroendocrine signaling.^4, 5, 24, 33^ They could also indirectly influence responses to LSD by affecting mood or emotional state before dosing, important predictors of the strength of LSD effects.^10^ However, no causal link between hormonal state and psychedelic drug responses has been established, and mechanistic studies are needed to further clarify the associations observed here.

It was interesting that the positive associations between sex hormones and subjective LSD effects appeared most robust in men. This may partially reflect sample characteristics: men were the largest group, and hormone values in men spanned a narrower range than in NC women. The comparatively low levels of E2 and P4 in men are nevertheless biologically meaningful.^87, 88^ PET research in healthy men has found that endogenous E2, but not testosterone, is positively associated with cortical 5-HT_2A_R binding.^89^ Because 80% of circulating E2 in men is produced by aromatization of testosterone, E2 effects could also partly reflect androgen metabolism.^88, 90^

Unlike the MEQ and 5D-ASC, hourly ratings were largely unrelated to E2 and P4, except for good drug effect. We used the AUC over eight hours to avoid underpowered three-way interaction tests. Because LSD effects peaked 2–3 hours after dosing, the AUC may have been a more diluted measure of acute drug effects than the questionnaires, which tend to be driven by peak effects. Relatedly, the observed sex differences in hourly ratings emerged during peak drug effects.

If corroborated by larger studies, our findings could have implications for dosing LSD and possibly other serotonergic psychedelics in women. It seems possible that some psychedelic effects could be stronger in women, particularly when E2 and P4 levels are high (e.g. late follicular and mid-luteal phases). Separately, they may also be stronger in women taking HC. Future research would benefit from more detailed investigation of the impact of biological sex and hormonal status on responses to psychedelics. A protocol for investigating variations in psilocybin effects by menstrual cycle phase already exists.^91^ Studies focused on other hormonal fluctuations (e.g. menopause) would also be valuable, as would controlled studies investigating the effects of HC, HRT, and other hormonal treatments on psychedelic effects. Future studies should randomize hormonal medications as part of the study design, as well as control for or incorporate different formulations (e.g. progestin-only contraception vs. CHC). Finally, it is important to investigate whether sex or hormonal status matters for LSD’s possible therapeutic^92, 93^ and neuroplastic^94^ effects. The intensity of the acute psychedelic experience may predict subsequent therapeutic responses,^3, 95^ raising the possibility that biological sex and hormonal status could impact the degree or nature of therapeutic benefits.^5^ Previous studies have reported weaker antidepressant^96^ and stronger anxiolytic^97^ effects in women after psilocybin, but this has not been investigated for LSD.

## Limitations

These preliminary data should be interpreted with important limitations in mind. The sample size was small, particularly for EEG analyses, and our findings require replication in well-powered samples. We did not correct for multiple comparisons, instead opting to control the number of tests with hierarchical gating. We limited this analysis to acute LSD effects and did not investigate post-acute outcomes. HC use was not randomized or counterbalanced, preventing causal inference. We could not control for variation in specific HC preparations or confirm HC use biologically. Our sample of NC women was also too small to control for menstrual cycle variation. Some E2 and P4 values in men and women taking HC were below the assay’s LoQ and may have been unreliable. We only measured plasma LSD once, eight hours after dosing, but repeated sampling would have been better for pharmacokinetic inferences. Finally, our findings in healthy women of reproductive age may not generalize to menopausal women or patient populations, some of whom may have altered 5-HT functionality.

## Conclusions

Taken together, these preliminary findings suggest that women report greater subjective and electrophysiological responses to LSD than men, particularly when taking HC. These data also provide the first human evidence that E2 and P4 may be associated with stronger subjective LSD effects in men and NC women. Our findings justify larger controlled trials investigating how biological sex, as well as endogenous and exogenous sex hormones, impact acute and persisting responses to serotonergic psychedelics.

## Acknowledgements

This study was funded by the University of Fribourg, Switzerland, by a grant from the Source Research Foundation (2022 Student Grant to AEC), and by a private philanthropic donation from Mr. Joel Richard.

