## Supplementary Materials for "Sex differences in subjective and EEG responses to LSD: associations with estradiol, progesterone, and hormonal contraception"


Calder et al. 2026


#### Supplementary Tables

*Table S1. Results of linear regressions assessing group differences in serum estradiol and progesterone. g = Hedges' g; HC = hormonal contraception; NC = naturally cycling. N = 39 (17 men, 10 NC women, 12 HC women).*

| | **Estimate** | **SE** | ***t / F*** | ***p*** | ***g*** |
|---|---|---|---|---|---|
| ***Estradiol*** | | | | | |
| **Omnibus** | | | **$F(2, 36) = 27.86$** | **<.001***** | |
| **Women − men** | **+0.863** | **0.279** | **+3.10** | **.004**** | **.79** |
| **NC women − men** | **+1.425** | **0.191** | **+7.46** | **<.001***** | **3.51** |
| HC women − men | +0.302 | 0.514 | +0.59 | .560 | .27 |
| **HC women − NC women** | **−1.123** | **0.539** | **−2.08** | **.044*** | **−.83** |
| ***Progesterone*** | | | | | |
| **Omnibus** | | | **$F(2, 36) = 11.19$** | **<.001***** | |
| **Women − men** | **+1.299** | **0.335** | **+3.88** | **<.001***** | **.91** |
| **NC women − men** | **+2.577** | **0.550** | **+4.68** | **<.001***** | **2.32** |
| HC women − men | +0.020 | 0.305 | +0.07 | .948 | .03 |
| **HC women − NC women** | **−2.557** | **0.586** | **−4.36** | **<.001***** | **−1.99** |

*Table S2. Results of a linear regression assessing group differences in MEQ total scores. MEQ = Mystical Experience Questionnaire; CI = confidence interval; g = Hedges' g; HC = hormonal contraception; NC = naturally cycling. N = 43 (20 men, 11 NC women, 12 HC women).*

| | **Estimate** | **SE** | **95% CI** | ***t / F*** | ***p*** | ***g*** |
|---|---|---|---|---|---|---|
| ***MEQ total*** | | | | | | |
| **Omnibus** | | | | | | |
| **Group** | | | | **$F(2, 40) = 3.98$** | **.027*** | |
| **Contrasts** | | | | | | |
| **Women − men** | **+16.5** | **6.3** | **3.8, 29.3** | **+2.62** | **.012*** | **.83** |
| **NC women − men** | **+18.9** | **6.8** | **5.2, 32.7** | **+2.79** | **.008**** | **.91** |
| HC women − men | +14.2 | 7.6 | −1.1, 29.4 | +1.87 | .068 | .65 |
| HC women − NC women | −4.8 | 6.9 | −18.7, 9.1 | −0.70 | .491 | −.29 |

*Table S3. Results of a linear regression assessing group differences in 5D-ASC total scores. 5D-ASC = 5-Dimensional Altered States of Consciousness Rating Scale; CI = confidence interval; g = Hedges' g; HC = hormonal contraception; NC = naturally cycling. N = 43 (20 men, 11 NC women, 12 HC women).*

| | **Estimate** | **SE** | **95% CI** | ***t / F*** | ***p*** | ***g*** |
|---|---|---|---|---|---|---|
| ***5D-ASC total*** | | | | | | |
| **Omnibus** | | | | | | |
| **Group** | | | | **F(2, 40) = 4.21** | **.022*** | |
| **Contrasts** | | | | | | |
| **Women − men** | **+13.8** | **5.9** | **1.9, 25.7** | **+2.34** | **.024*** | **.74** |
| NC women − men | +10.2 | 7.7 | −5.5, 25.8 | +1.31 | .197 | .50 |
| **HC women − men** | **+17.4** | **6.0** | **5.3, 29.5** | **+2.90** | **.006**** | **.95** |
| HC women − NC women | +7.2 | 7.3 | −7.5, 21.9 | +0.99 | .327 | .43 |

*Table S4. Results of linear regressions assessing group differences in 5D-ASC subscale scores. 5D-ASC = 5-Dimensional Altered States of Consciousness Rating Scale; CI = confidence interval; g = Hedges' g; HC = hormonal contraception; NC = naturally cycling. N = 43 (20 men, 11 NC women, 12 HC women).*

| | **Estimate** | **SE** | **95% CI** | ***t / F*** | ***p*** | ***g*** |
|---|---|---|---|---|---|---|
| ***Oceanic Boundlessness*** | | | | | | |
| **Omnibus** | | | | | | |
| **Group** | | | | **F(2, 40) = 3.59** | **.037*** | |
| **Contrasts** | | | | | | |
| **Women − men** | **+19.0** | **7.8** | **3.3, 34.7** | **+2.45** | **.019*** | **.78** |
| NC women − men | +16.4 | 9.6 | −3.0, 35.8 | +1.71 | .095 | .61 |
| **HC women − men** | **+21.6** | **8.1** | **5.2, 38.0** | **+2.66** | **.011*** | **.86** |
| HC women − NC women | +5.2 | 8.7 | −12.3, 22.7 | +0.60 | .552 | .26 |
| ***Anxious Ego Dissolution*** | | | | | | |
| **Omnibus** | | | | | | |
| Group | | | | F(2, 40) = 1.11 | .339 | |
| ***Visionary Restructuralization*** | | | | | | |
| **Omnibus** | | | | | | |
| Group | | | | F(2, 40) = 1.10 | .343 | |
| ***Auditory Alterations*** | | | | | | |
| **Omnibus** | | | | | | |
| Group | | | | F(2, 40) = 1.53 | .228 | |
| ***Vigilance Reduction*** | | | | | | |
| **Omnibus** | | | | | | |
| **Group** | | | | **F(2, 40) = 5.72** | **.007**** | |
| **Contrasts** | | | | | | |
| **Women − men** | **+20.5** | **7.1** | **6.2, 34.8** | **+2.90** | **.006**** | **.89** |
| NC women − men | +14.1 | 9.5 | −5.2, 33.4 | +1.47 | .148 | .61 |
| **HC women − men** | **+27.0** | **8.1** | **10.6, 43.3** | **+3.34** | **.002**** | **1.26** |
| HC women − NC women | +12.9 | 10.6 | −8.6, 34.4 | +1.21 | .233 | .51 |

*Table S5. Results of linear mixed models assessing group differences in hourly drug effect ratings over time. g = Hedges' g; HC = hormonal contraception; NC = naturally cycling. N = 43 (20 men, 11 NC women, 12 HC women).*

| | **Estimate** | **SE** | ***t / F*** | ***p*** | ***g*** |
|---|---|---|---|---|---|
| ***Any drug effect*** | | | | | |
| **Omnibus** | | | | | |
| Group | | | F(2, 39.7) = 0.13 | .877 | |
| **Time** | | | **F(7, 276.9) = 129.81** | **<.001***** | |
| **Group × time** | | | **F(14, 276.9) = 1.76** | **.044*** | |
| **Contrasts** | | | | | |
| *1 h* | | | | | |
| Women − men | +8.7 | 6.5 | +1.35 | .181 | .31 |
| NC women − men | +6.1 | 8.0 | +0.77 | .443 | .21 |
| HC women − men | +11.3 | 7.7 | +1.47 | .145 | .42 |
| HC women − NC women | +5.2 | 8.9 | +0.59 | .556 | .17 |
| *2 h* | | | | | |
| Women − men | +10.6 | 6.5 | +1.63 | .106 | .57 |
| NC women − men | +7.0 | 8.0 | +0.87 | .384 | .33 |
| HC women − men | +14.2 | 7.7 | +1.83 | .070 | .79 |
| HC women − NC women | +7.2 | 8.9 | +0.81 | .417 | .48 |
| *3 h* | | | | | |
| Women − men | +5.7 | 6.5 | +0.88 | .378 | .32 |
| NC women − men | +0.9 | 8.0 | +0.11 | .912 | .04 |
| HC women − men | +10.6 | 7.7 | +1.37 | .174 | .55 |
| HC women − NC women | +9.7 | 8.9 | +1.10 | .276 | .94 |
| *4 h* | | | | | |
| Women − men | −0.0 | 6.5 | −0.01 | .994 | −.00 |
| NC women − men | −2.1 | 8.0 | −0.26 | .793 | −.08 |
| HC women − men | +2.0 | 7.7 | +0.26 | .797 | .08 |
| HC women − NC women | +4.1 | 8.9 | +0.46 | .645 | .22 |
| *5 h* | | | | | |
| Women − men | −10.9 | 6.5 | −1.68 | .096 | −.44 |
| NC women − men | −13.3 | 8.0 | −1.67 | .098 | −.53 |
| HC women − men | −8.5 | 7.7 | −1.10 | .275 | −.33 |
| HC women − NC women | +4.8 | 8.9 | +0.54 | .591 | .19 |
| *6 h* | | | | | |
| Women − men | −8.1 | 6.5 | −1.23 | .221 | −.39 |
| NC women − men | −8.2 | 8.0 | −1.03 | .305 | −.39 |
| HC women − men | −7.9 | 7.8 | −1.01 | .315 | −.38 |
| HC women − NC women | +0.4 | 8.9 | +0.04 | .966 | .02 |
| *7 h* | | | | | |
| Women − men | −6.9 | 6.5 | −1.06 | .290 | −.36 |
| NC women − men | −5.5 | 8.0 | −0.68 | .495 | −.25 |
| HC women − men | −8.4 | 7.8 | −1.08 | .282 | −.44 |
| HC women − NC women | −2.9 | 8.9 | −0.33 | .740 | −.17 |
| *8 h* | | | | | |
| Women − men | −4.7 | 6.5 | −0.71 | .476 | −.29 |
| NC women − men | −3.3 | 8.0 | −0.41 | .685 | −.17 |
| HC women − men | −6.1 | 7.8 | −0.78 | .435 | −.40 |
| HC women − NC women | −2.8 | 8.9 | −0.32 | .748 | −.18 |

| | **Estimate** | **SE** | ***t / F*** | ***p*** | ***g*** |
|---|---|---|---|---|---|
| ***Ego dissolution*** | | | | | |
| **Omnibus** | | | | | |
| Group | | | $F(2, 39.4) = 1.73$ | .191 | |
| **Time** | | | **$F(7, 274.7) = 41.78$** | **<.001***** | |
| **Group × time** | | | **$F(14, 274.7) = 2.28$** | **.006**** | |
| **Contrasts** | | | | | |
| *1 h* | | | | | |
| **Women − men** | **+21.6** | **8.3** | **+2.60** | **.010*** | **.70** |
| NC women − men | +10.9 | 10.2 | +1.07 | .287 | .40 |
| **HC women − men** | **+32.2** | **9.9** | **+3.26** | **.001**** | **1.05** |
| HC women − NC women | +21.4 | 11.3 | +1.89 | .061 | .63 |
| *2 h* | | | | | |
| **Women − men** | **+20.7** | **8.3** | **+2.49** | **.014*** | **.52** |
| NC women − men | +14.1 | 10.2 | +1.39 | .168 | .34 |
| **HC women − men** | **+27.2** | **9.9** | **+2.75** | **.007**** | **.68** |
| HC women − NC women | +13.1 | 11.3 | +1.16 | .248 | .34 |
| *3 h* | | | | | |
| **Women − men** | **+19.9** | **8.3** | **+2.39** | **.018*** | **.59** |
| NC women − men | +13.4 | 10.2 | +1.32 | .189 | .37 |
| **HC women − men** | **+26.5** | **10.1** | **+2.62** | **.010**** | **.80** |
| HC women − NC women | +13.0 | 11.5 | +1.14 | .258 | .39 |
| *4 h* | | | | | |
| Women − men | +5.9 | 8.3 | +0.71 | .480 | .17 |
| NC women − men | −6.0 | 10.2 | −0.59 | .556 | −.20 |
| HC women − men | +17.7 | 9.9 | +1.79 | .075 | .52 |
| **HC women − NC women** | **+23.8** | **11.3** | **+2.10** | **.038*** | **.66** |
| *5 h* | | | | | |
| Women − men | +4.1 | 8.4 | +0.49 | .627 | .15 |
| NC women − men | +0.4 | 10.2 | +0.04 | .971 | .01 |
| HC women − men | +7.8 | 10.0 | +0.78 | .436 | .29 |
| HC women − NC women | +7.4 | 11.3 | +0.66 | .513 | .24 |
| *6 h* | | | | | |
| Women − men | −5.7 | 8.4 | −0.68 | .495 | −.32 |
| NC women − men | −7.5 | 10.2 | −0.73 | .464 | −.40 |
| HC women − men | −3.9 | 10.0 | −0.39 | .694 | −.21 |
| HC women − NC women | +3.6 | 11.3 | +0.32 | .752 | .22 |
| *7 h* | | | | | |
| Women − men | −5.3 | 8.4 | −0.63 | .530 | −.39 |
| NC women − men | −6.1 | 10.2 | −0.59 | .553 | −.45 |
| HC women − men | −4.5 | 10.0 | −0.45 | .655 | −.32 |
| HC women − NC women | +1.6 | 11.3 | +0.14 | .886 | .12 |
| *8 h* | | | | | |
| Women − men | −3.8 | 8.4 | −0.45 | .654 | −.48 |
| NC women − men | −4.9 | 10.2 | −0.48 | .631 | −.67 |
| HC women − men | −2.6 | 10.0 | −0.26 | .796 | −.31 |
| HC women − NC women | +2.3 | 11.3 | +0.21 | .836 | .30 |

| | **Estimate** | **SE** | ***t / F*** | ***p*** | ***g*** |
|---|---|---|---|---|---|
| ***Good drug effect*** | | | | | |
| **Omnibus** | | | | | |
| Group | | | $F(2, 39.9) = 0.11$ | .895 | |
| **Time** | | | **$F(7, 275.2) = 52.45$** | **<.001***** | |
| **Group × time** | | | **$F(14, 275.2) = 1.79$** | **.040*** | |
| **Contrasts** | | | | | |
| *1 h* | | | | | |
| Women − men | +8.4 | 8.1 | +1.04 | .300 | .30 |
| NC women − men | +9.6 | 9.9 | +0.97 | .334 | .32 |
| HC women − men | +7.2 | 9.7 | +0.75 | .458 | .26 |
| HC women − NC women | −2.4 | 11.0 | −0.22 | .826 | −.09 |
| *2 h* | | | | | |
| **Women − men** | **+17.2** | **8.1** | **+2.13** | **.035*** | **.74** |
| **NC women − men** | **+21.1** | **9.9** | **+2.13** | **.035*** | **.87** |
| HC women − men | +13.3 | 9.7 | +1.38 | .171 | .50 |
| HC women − NC women | −7.8 | 11.0 | −0.71 | .480 | −.47 |
| *3 h* | | | | | |
| Women − men | +5.5 | 8.1 | +0.68 | .499 | .26 |
| NC women − men | +10.6 | 9.9 | +1.07 | .287 | .48 |
| HC women − men | +0.4 | 9.8 | +0.04 | .966 | .02 |
| HC women − NC women | −10.2 | 11.2 | −0.91 | .364 | −.60 |
| *4 h* | | | | | |
| Women − men | −1.6 | 8.1 | −0.20 | .842 | −.06 |
| NC women − men | +1.0 | 9.9 | +0.10 | .917 | .04 |
| HC women − men | −4.3 | 9.7 | −0.44 | .660 | −.14 |
| HC women − NC women | −5.3 | 11.0 | −0.48 | .632 | −.21 |
| *5 h* | | | | | |
| Women − men | −12.2 | 8.2 | −1.50 | .136 | −.44 |
| NC women − men | −12.9 | 10.0 | −1.29 | .198 | −.48 |
| HC women − men | −11.6 | 9.7 | −1.19 | .236 | −.40 |
| HC women − NC women | +1.4 | 11.0 | +0.12 | .902 | .05 |
| *6 h* | | | | | |
| Women − men | −12.8 | 8.2 | −1.57 | .118 | −.46 |
| NC women − men | −15.6 | 10.0 | −1.56 | .120 | −.52 |
| HC women − men | −10.1 | 9.7 | −1.03 | .303 | −.36 |
| HC women − NC women | +5.6 | 11.0 | +0.50 | .615 | .20 |
| *7 h* | | | | | |
| Women − men | −9.0 | 8.2 | −1.10 | .274 | −.33 |
| NC women − men | −8.5 | 10.0 | −0.85 | .397 | −.28 |
| HC women − men | −9.5 | 9.7 | −0.97 | .333 | −.35 |
| HC women − NC women | −1.0 | 11.0 | −0.09 | .931 | −.04 |
| *8 h* | | | | | |
| Women − men | −8.2 | 8.2 | −1.00 | .318 | −.28 |
| NC women − men | −6.2 | 10.0 | −0.62 | .538 | −.20 |
| HC women − men | −10.2 | 9.7 | −1.05 | .297 | −.35 |
| HC women − NC women | −4.0 | 11.0 | −0.36 | .717 | −.13 |
| ***Bad drug effect*** | | | | | |
| **Omnibus** | | | | | |
| Group | | | $F(2, 40.0) = 0.76$ | .476 | |
| **Time** | | | **$F(7, 276.2) = 2.50$** | **.017*** | |
| Group × time | | | $F(14, 276.2) = 0.98$ | .476 | |

*Table S6. Results of a linear regression assessing estradiol as a predictor of MEQ total scores. Results were robust to varying LoD substitution rules. MEQ = Mystical Experience Questionnaire; CI = confidence interval; HC = hormonal contraception; NC = naturally cycling; LoD = limit of detection; $\eta p^2$ = partial eta squared. N = 39 (17 men, 10 NC women, 12 HC women).*

| | ***n*** | ***b*** | **SE** | **95% CI** | ***t / F*** | ***p*** | **Effect size** |
|---|---|---|---|---|---|---|---|
| ***MEQ total*** | | | | | | | |
| **Omnibus** | | | | | | | |
| **Estradiol** | **39** | **+21.4** | **5.8** | **9.6, 33.2** | **$F(1, 33) = 13.54$** | **<.001***** | **$\eta p^2 = .29$** |
| **Group** | | | | | **$F(2, 33) = 6.70$** | **.004**** | **$\eta p^2 = .29$** |
| **Estradiol × group** | | | | | **$F(2, 33) = 6.91$** | **.003**** | **$\eta p^2 = .30$** |
| **Slopes by group** | | | | | | | |
| **Men** | **17** | **+48.8** | **15.6** | **17.0, 80.5** | **+3.13** | **.004**** | **$r = .48$** |
| **NC women** | **10** | **+16.7** | **7.0** | **2.4, 31.0** | **+2.37** | **.024*** | **$r = .38$** |
| HC women | 12 | −1.2 | 3.5 | −8.3, 5.8 | −0.36 | .720 | $r = -.06$ |
| ***Sensitivity analyses*** | | | | | | | |
| *LoD substitution* | | | | | | | |
| Estradiol | | | | | $F(1, 33) = 13.51$ to $13.57$ | <.001*** | $\eta p^2 = .29$ |
| Estradiol × group | | | | | $F(2, 33) = 6.78$ to $7.05$ | .003** | $\eta p^2 = .29$ to $.30$ |
| Men | | +48.8 | 15.6 | 17.0, 80.5 | +3.13 | .004** | $r = .48$ |
| NC women | | +16.7 | 7.0 | 2.4, 31.0 | +2.37 | .024* | $r = .38$ |

*Table S7. Results of a linear regression assessing progesterone as a predictor of MEQ total scores. Progesterone’s association with MEQ scores was reduced to trend-level under LoD/2. MEQ = Mystical Experience Questionnaire; CI = confidence interval; HC = hormonal contraception; NC = naturally cycling; LoD = limit of detection; $\eta p^2$ = partial eta squared. N = 39 (17 men, 10 NC women, 12 HC women).*

| | ***n*** | ***b*** | **SE** | **95% CI** | ***F*** | ***p*** | $\mathbf{\eta p^2}$ |
|---|---|---|---|---|---|---|---|
| ***MEQ total*** | | | | | | | |
| **Progesterone** | **39** | **+7.5** | **3.4** | **0.5, 14.5** | **F(1, 33) = 4.80** | **.036*** | **.13** |
| Group | | | | | F(2, 33) = 0.62 | .543 | .04 |
| Progesterone × group | | | | | F(2, 33) = 2.66 | .085 | .14 |
| ***Sensitivity analyses*** | | | | | | | |
| *LoD substitution* | | | | | | | |
| Progesterone | | | | | F(1, 33) = 3.71 to 5.28 | .028* to .063 | .10 to .14 |

*Table S8. Results of a linear regression assessing estradiol as a predictor of 5D-ASC total scores. Results were robust to varying LoD substitution rules. 5D-ASC = 5-Dimensional Altered States of Consciousness Rating Scale; CI = confidence interval; HC = hormonal contraception; NC = naturally cycling; LoD = limit of detection; $\eta p^2$ = partial eta squared. N = 39 (17 men, 10 NC women, 12 HC women).*

| | ***n*** | ***b*** | **SE** | **95% CI** | ***t / F*** | ***p*** | **Effect size** |
|---|---|---|---|---|---|---|---|
| ***5D-ASC total*** | | | | | | | |
| **Omnibus** | | | | | | | |
| **Estradiol** | **39** | **+22.5** | **7.7** | **6.8, 38.1** | **$F(1, 33) = 8.50$** | **.006**** | **$\eta p^2 = .20$** |
| **Group** | | | | | **$F(2, 33) = 4.57$** | **.018*** | **$\eta p^2 = .22$** |
| **Estradiol × group** | | | | | **$F(2, 33) = 3.90$** | **.030*** | **$\eta p^2 = .19$** |
| **Slopes by group** | | | | | | | |
| **Men** | **17** | **+38.3** | **16.4** | **4.9, 71.7** | **+2.34** | **.026*** | **$r = .38$** |
| NC women | 10 | +28.3 | 16.1 | −4.6, 61.1 | +1.75 | .089 | $r = .29$ |
| HC women | 12 | +0.9 | 2.2 | −3.7, 5.4 | +0.38 | .705 | $r = .07$ |
| ***Sensitivity analyses*** | | | | | | | |
| *LoD substitution* | | | | | | | |
| Estradiol | | | | | $F(1, 33) = 8.49$ to $8.51$ | .006** | $\eta p^2 = .20$ to $.21$ |
| Estradiol × group | | | | | $F(2, 33) = 3.89$ to $3.91$ | .030* | $\eta p^2 = .19$ |
| Men | | +38.3 | 16.4 | 4.9, 71.7 | +2.34 | .026* | $r = .38$ |

*Table S9. Results of a linear regression assessing progesterone as a predictor of 5D-ASC total scores. Results were robust to varying LoD substitution rules. 5D-ASC = 5-Dimensional Altered States of Consciousness Rating Scale; CI = confidence interval; HC = hormonal contraception; NC = naturally cycling; LoD = limit of detection; $\eta p^2$ = partial eta squared. N = 39 (17 men, 10 NC women, 12 HC women).*

| | ***n*** | ***b*** | **SE** | **95% CI** | ***F*** | ***p*** | **$\eta p^2$** |
|---|---|---|---|---|---|---|---|
| ***5D-ASC total*** | | | | | | | |
| **Progesterone** | **39** | **+9.9** | **3.0** | **3.8, 15.9** | **$F(1, 33) = 11.03$** | **.002**** | **.25** |
| Group | | | | | $F(2, 33) = 2.87$ | .071 | .15 |
| Progesterone × group | | | | | $F(2, 33) = 3.15$ | .056 | .16 |
| ***Sensitivity analyses*** | | | | | | | |
| *LoD substitution* | | | | | | | |
| Progesterone | | | | | $F(1, 33) = 8.02$ to $13.41$ | <.001*** to .008** | .20 to .29 |

*Table S10. Results of linear regressions assessing estradiol as a predictor of 5D-ASC subscale scores. Results were robust to varying LoD substitution rules. 5D-ASC = 5-Dimensional Altered States of Consciousness Rating Scale; CI = confidence interval; HC = hormonal contraception; NC = naturally cycling; LoD = limit of detection; $\eta p^2$ = partial eta squared. N = 39 (17 men, 10 NC women, 12 HC women).*

| | ***n*** | ***b*** | **SE** | **95% CI** | ***t / F*** | ***p*** | **Effect size** |
|---|---|---|---|---|---|---|---|
| ***Oceanic Boundlessness*** | | | | | | | |
| **Omnibus** | | | | | | | |
| **Estradiol** | **39** | **+32.1** | **11.0** | **9.8, 54.3** | **F(1, 33) = 8.56** | **.006**** | **$\eta p^2$ = .21** |
| **Group** | | | | | **F(2, 33) = 5.08** | **.012*** | **$\eta p^2$ = .24** |
| **Estradiol × group** | | | | | **F(2, 33) = 4.69** | **.016*** | **$\eta p^2$ = .22** |
| **Slopes by group** | | | | | | | |
| **Men** | **17** | **+67.0** | **24.4** | **17.4, 116.6** | **+2.75** | **.010**** | **r = .43** |
| NC women | 10 | +30.1 | 21.7 | −14.0, 74.3 | +1.39 | .174 | r = .23 |
| HC women | 12 | −1.0 | 3.8 | −8.8, 6.8 | −0.26 | .800 | r = −.04 |
| ***Sensitivity analyses*** | | | | | | | |
| *LoD substitution* | | | | | | | |
| Estradiol | | | | | F(1, 33) = 8.53 to 8.58 | .006** | $\eta p^2$ = .21 |
| Estradiol × group | | | | | F(2, 33) = 4.65 to 4.73 | .016* to .017* | $\eta p^2$ = .22 |
| Men | | +67.0 | 24.4 | 17.4, 116.6 | +2.75 | .010** | r = .43 |
| ***Anxious Ego Dissolution*** | | | | | | | |
| **Omnibus** | | | | | | | |
| Estradiol | 39 | +15.6 | 8.2 | −1.2, 32.3 | F(1, 33) = 3.58 | .067 | $\eta p^2$ = .10 |
| Group | | | | | F(2, 33) = 1.57 | .223 | $\eta p^2$ = .09 |
| Estradiol × group | | | | | F(2, 33) = 1.11 | .342 | $\eta p^2$ = .06 |
| ***Visionary Restructuralization*** | | | | | | | |
| **Omnibus** | | | | | | | |
| **Estradiol** | **39** | **+30.6** | **10.4** | **9.5, 51.7** | **F(1, 33) = 8.67** | **.006**** | **$\eta p^2$ = .21** |
| **Group** | | | | | **F(2, 33) = 3.72** | **.035*** | **$\eta p^2$ = .18** |
| **Estradiol × group** | | | | | **F(2, 33) = 3.45** | **.043*** | **$\eta p^2$ = .17** |
| **Slopes by group** | | | | | | | |
| **Men** | **17** | **+55.0** | **23.1** | **8.1, 101.9** | **+2.38** | **.023*** | **r = .38** |
| NC women | 10 | +33.8 | 20.5 | −8.0, 75.6 | +1.64 | .110 | r = .27 |
| HC women | 12 | +3.0 | 4.0 | −5.1, 11.0 | +0.75 | .460 | r = .13 |
| ***Sensitivity analyses*** | | | | | | | |
| *LoD substitution* | | | | | | | |
| Estradiol | | | | | F(1, 33) = 8.65 to 8.70 | .006** | $\eta p^2$ = .21 |
| Estradiol × group | | | | | F(2, 33) = 3.45 to 3.46 | .043* to .044* | $\eta p^2$ = .17 |
| Men | | +55.0 | 23.1 | 8.1, 101.9 | +2.38 | .023* | r = .38 |

| | ***n*** | ***b*** | **SE** | **95% CI** | ***t / F*** | ***p*** | **Effect size** |
|---|---|---|---|---|---|---|---|
| ***Auditory Alterations*** | | | | | | | |
| **Omnibus** | | | | | | | |
| **Estradiol** | **39** | **+20.3** | **7.3** | **5.5, 35.2** | **$F(1, 33) = 7.77$** | **.009**** | **$\eta p^2 = .19$** |
| **Group** | | | | | **$F(2, 33) = 4.09$** | **.026*** | **$\eta p^2 = .20$** |
| Estradiol × group | | | | | $F(2, 33) = 3.28$ | .050 | $\eta p^2 = .17$ |
| ***Sensitivity analyses*** | | | | | | | |
| *LoD substitution* | | | | | | | |
| Estradiol | | | | | $F(1, 33) = 7.76$ to $7.78$ | .009** | $\eta p^2 = .19$ |
| ***Vigilance Reduction*** | | | | | | | |
| **Omnibus** | | | | | | | |
| Estradiol | 39 | +3.7 | 12.3 | −21.3, 28.7 | $F(1, 33) = 0.09$ | .766 | $\eta p^2 = .00$ |
| Group | | | | | $F(2, 33) = 0.34$ | .713 | $\eta p^2 = .02$ |
| Estradiol × group | | | | | $F(2, 33) = 0.21$ | .814 | $\eta p^2 = .01$ |

*Table S11. Results of linear regressions assessing progesterone as a predictor of 5D-ASC subscale scores. Progesterone’s associations with Visionary Restructuralization and Auditory Alterations were reduced to trend-level under LoD/2; other results were robust to varying LoD substitution rules. 5D-ASC = 5-Dimensional Altered States of Consciousness Rating Scale; CI = confidence interval; HC = hormonal contraception; NC = naturally cycling; LoD = limit of detection; $\eta p^2$ = partial eta squared. N = 39 (17 men, 10 NC women, 12 HC women).*

| | *n* | *b* | SE | 95% CI | *F* | *p* | $\eta p^2$ |
|---|---|---|---|---|---|---|---|
| ***Oceanic Boundlessness*** | | | | | | | |
| **Progesterone** | **39** | **+11.4** | **3.9** | **3.4, 19.3** | **F(1, 33) = 8.52** | **.006**** | **.21** |
| Group | | | | | F(2, 33) = 1.34 | .275 | .08 |
| Progesterone × group | | | | | F(2, 33) = 2.58 | .091 | .14 |
| ***Sensitivity analyses*** | | | | | | | |
| *LoD substitution* | | | | | | | |
| Progesterone | | | | | F(1, 33) = 5.79 to 10.45 | .003** to .022* | .15 to .24 |
| ***Anxious Ego Dissolution*** | | | | | | | |
| **Progesterone** | **39** | **+10.7** | **3.9** | **2.7, 18.7** | **F(1, 33) = 7.45** | **.010*** | **.18** |
| Group | | | | | F(2, 33) = 1.42 | .255 | .08 |
| Progesterone × group | | | | | F(2, 33) = 1.03 | .366 | .06 |
| ***Sensitivity analyses*** | | | | | | | |
| *LoD substitution* | | | | | | | |
| Progesterone | | | | | F(1, 33) = 6.90 to 8.11 | .008** to .013* | .17 to .20 |
| ***Visionary Restructuralization*** | | | | | | | |
| **Progesterone** | **39** | **+9.9** | **4.7** | **0.3, 19.5** | **F(1, 33) = 4.38** | **.044*** | **.12** |
| Group | | | | | F(2, 33) = 0.44 | .650 | .03 |
| Progesterone × group | | | | | F(2, 33) = 1.97 | .155 | .11 |
| ***Sensitivity analyses*** | | | | | | | |
| *LoD substitution* | | | | | | | |
| Progesterone | | | | | F(1, 33) = 3.10 to 5.50 | .025* to .088 | .09 to .14 |
| ***Auditory Alterations*** | | | | | | | |
| **Progesterone** | **39** | **+10.4** | **5.1** | **0.1, 20.8** | **F(1, 33) = 4.24** | **.047*** | **.11** |
| Group | | | | | F(2, 33) = 0.33 | .721 | .02 |
| Progesterone × group | | | | | F(2, 33) = 1.45 | .250 | .08 |
| ***Sensitivity analyses*** | | | | | | | |
| *LoD substitution* | | | | | | | |
| Progesterone | | | | | F(1, 33) = 3.30 to 5.01 | .032* to .079 | .09 to .13 |

| | *n* | *b* | SE | 95% CI | *F* | *p* | $\eta p^2$ |
|---|---|---|---|---|---|---|---|
| ***Vigilance Reduction*** | | | | | | | |
| Progesterone | 39 | +4.4 | 4.8 | −5.3, 14.1 | F(1, 33) = 0.85 | .364 | .02 |
| **Group** | | | | | **F(2, 33) = 5.05** | **.012*** | **.23** |
| Progesterone × group | | | | | F(2, 33) = 0.90 | .415 | .05 |

*Table S12. Results of linear regressions assessing estradiol as a predictor of hourly drug effect ratings, quantified as area under the curve from 0 to 8 h. Results were robust to varying LoD substitution rules. CI = confidence interval; HC = hormonal contraception; NC = naturally cycling; LoD = limit of detection; $\eta p^2$ = partial eta squared. N = 38 (16 men, 10 NC women, 12 HC women) for any drug effect; N = 37 (16 men, 10 NC women, 11 HC women) for ego dissolution, good drug effect and bad drug effect.*

| | *n* | *b* | SE | 95% CI | *F* | *p* | $\eta p^2$ |
|---|---|---|---|---|---|---|---|
| ***Any drug effect*** | | | | | | | |
| Estradiol | 38 | +80.5 | 50.4 | −22.1, 183.1 | F(1, 32) = 2.55 | .120 | .07 |
| Group | | | | | F(2, 32) = 2.02 | .150 | .11 |
| Estradiol × group | | | | | F(2, 32) = 1.97 | .156 | .11 |
| ***Ego dissolution*** | | | | | | | |
| Estradiol | 37 | +41.8 | 70.3 | −101.6, 185.3 | F(1, 31) = 0.35 | .556 | .01 |
| Group | | | | | F(2, 31) = 0.20 | .820 | .01 |
| Estradiol × group | | | | | F(2, 31) = 0.08 | .927 | .00 |
| ***Good drug effect*** | | | | | | | |
| **Estradiol** | **37** | **+103.8** | **49.9** | **2.1, 205.5** | **F(1, 31) = 4.33** | **.046*** | **.12** |
| Group | | | | | F(2, 31) = 2.97 | .066 | .16 |
| Estradiol × group | | | | | F(2, 31) = 3.12 | .058 | .17 |
| ***Sensitivity analyses*** | | | | | | | |
| *LoD substitution* | | | | | | | |
| Estradiol | | | | | F(1, 31) = 4.30 to 4.36 | .045* to .047* | .12 |
| ***Bad drug effect*** | | | | | | | |
| Estradiol | 37 | +0.8 | 39.1 | −79.1, 80.6 | F(1, 31) = 0.00 | .985 | .00 |
| Group | | | | | F(2, 31) = 0.42 | .660 | .03 |
| Estradiol × group | | | | | F(2, 31) = 0.18 | .840 | .01 |

*Table S13. Results of linear regressions assessing progesterone as a predictor of hourly drug effect ratings, quantified as area under the curve from 0 to 8 h. CI = confidence interval; HC = hormonal contraception; NC = naturally cycling; $\eta p^2$ = partial eta squared. N = 38 (16 men, 10 NC women, 12 HC women) for any drug effect; N = 37 (16 men, 10 NC women, 11 HC women) for ego dissolution, good drug effect and bad drug effect.*

| | $n$ | $b$ | SE | 95% CI | $F$ | $p$ | $\eta p^2$ |
|---|---|---|---|---|---|---|---|
| ***Any drug effect*** | | | | | | | |
| Progesterone | 38 | +13.4 | 21.7 | −30.9, 57.6 | $F(1, 32) = 0.38$ | .543 | .01 |
| Group | | | | | $F(2, 32) = 0.90$ | .418 | .05 |
| Progesterone × group | | | | | $F(2, 32) = 0.05$ | .952 | .00 |
| ***Ego dissolution*** | | | | | | | |
| Progesterone | 37 | +19.0 | 29.1 | −40.4, 78.3 | $F(1, 31) = 0.43$ | .519 | .01 |
| Group | | | | | $F(2, 31) = 1.71$ | .197 | .10 |
| Progesterone × group | | | | | $F(2, 31) = 1.74$ | .191 | .10 |
| ***Good drug effect*** | | | | | | | |
| Progesterone | 37 | +18.4 | 29.9 | −42.6, 79.4 | $F(1, 31) = 0.38$ | .543 | .01 |
| Group | | | | | $F(2, 31) = 0.04$ | .959 | .00 |
| Progesterone × group | | | | | $F(2, 31) = 0.39$ | .679 | .02 |
| ***Bad drug effect*** | | | | | | | |
| Progesterone | 37 | +17.4 | 18.3 | −19.9, 54.6 | $F(1, 31) = 0.91$ | .349 | .03 |
| Group | | | | | $F(2, 31) = 1.41$ | .260 | .08 |
| Progesterone × group | | | | | $F(2, 31) = 0.79$ | .463 | .05 |

*Table S14. Results of linear mixed models assessing the effect of LSD on global oscillatory power. Estimates are the LSD − placebo difference in log10 power. CI = confidence interval; dz = Cohen's dz. N = 35.*

| | Estimate | 95% CI | Change, % | *t* | *p* | *dz* |
|---|---|---|---|---|---|---|
| **Broadband** | **−0.210** | **−0.253, −0.168** | **−38.4** | **−10.08** | **<.001***** | **−1.70** |
| **Delta** | **−0.067** | **−0.126, −0.008** | **−14.3** | **−2.30** | **.028*** | **−.37** |
| **Theta** | **−0.294** | **−0.363, −0.226** | **−49.2** | **−8.75** | **<.001***** | **−1.48** |
| **Alpha** | **−0.315** | **−0.399, −0.230** | **−51.5** | **−7.60** | **<.001***** | **−1.28** |
| **Beta** | **−0.185** | **−0.226, −0.144** | **−34.7** | **−9.15** | **<.001***** | **−1.55** |

*Table S15. Results of linear regressions assessing group differences in LSD-induced changes in global oscillatory power. CI = confidence interval; g = Hedges' g; HC = hormonal contraception; NC = naturally cycling. N = 35 (15 men, 10 NC women, 10 HC women).*

| | Estimate | SE | 95% CI | *t / F* | *p* | *g* |
|---|---|---|---|---|---|---|
| ***Broadband*** | | | | | | |
| **Omnibus** | | | | | | |
| **Group** | | | | **F(2, 32) = 4.20** | **.024*** | |
| **Contrasts** | | | | | | |
| **Women − men** | **−0.082** | **0.040** | **−0.163, −0.0004** | **−2.05** | **.049*** | **−.68** |
| NC women − men | −0.027 | 0.047 | −0.123, 0.069 | −0.57 | .571 | −.23 |
| **HC women − men** | **−0.137** | **0.048** | **−0.235, −0.038** | **−2.83** | **.008**** | **−1.17** |
| **HC women − NC women** | **−0.110** | **0.052** | **−0.216, −0.003** | **−2.10** | **.043*** | **−.95** |
| ***Delta*** | | | | | | |
| Women − men | −0.098 | 0.062 | −0.224, 0.027 | −1.59 | .121 | −.53 |
| NC women − men | −0.087 | 0.086 | −0.262, 0.089 | −1.01 | .321 | −.46 |
| HC women − men | −0.110 | 0.072 | −0.256, 0.036 | −1.53 | .135 | −.67 |
| HC women − NC women | −0.023 | 0.099 | −0.225, 0.179 | −0.23 | .818 | −.10 |
| ***Theta*** | | | | | | |
| Women − men | −0.107 | 0.065 | −0.240, 0.026 | −1.63 | .112 | −.54 |
| NC women − men | −0.032 | 0.081 | −0.196, 0.133 | −0.39 | .698 | −.17 |
| **HC women − men** | **−0.182** | **0.082** | **−0.348, −0.016** | **−2.23** | **.033*** | **−.96** |
| HC women − NC women | −0.150 | 0.096 | −0.347, 0.046 | −1.56 | .129 | −.70 |
| ***Alpha*** | | | | | | |
| Women − men | −0.159 | 0.084 | −0.329, 0.011 | −1.91 | .066 | −.66 |
| NC women − men | −0.097 | 0.088 | −0.277, 0.082 | −1.11 | .277 | −.43 |
| HC women − men | −0.221 | 0.110 | −0.445, 0.003 | −2.01 | .053 | −.85 |
| HC women − NC women | −0.124 | 0.109 | −0.345, 0.098 | −1.14 | .264 | −.51 |
| ***Beta*** | | | | | | |
| Women − men | −0.050 | 0.041 | −0.135, 0.034 | −1.21 | .235 | −.41 |
| NC women − men | +0.005 | 0.046 | −0.089, 0.100 | +0.12 | .908 | .04 |
| **HC women − men** | **−0.106** | **0.048** | **−0.204, −0.007** | **−2.19** | **.036*** | **−.86** |
| **HC women − NC women** | **−0.111** | **0.046** | **−0.204, −0.018** | **−2.44** | **.020*** | **−1.10** |

*Table S16. Results of linear regressions assessing estradiol and progesterone as predictors of LSD-induced changes in global oscillatory power. CI = confidence interval; HC = hormonal contraception; NC = naturally cycling; $\eta p^2$ = partial eta squared. N = 31 (12 men, 9 NC women, 10 HC women).*

| | ***n*** | ***b*** | **SE** | **95% CI** | ***F*** | ***p*** | **$\eta p^2$** |
| --- | --- | --- | --- | --- | --- | --- | --- |
| ***Broadband, estradiol*** | | | | | | | |
| Estradiol | 31 | −0.014 | 0.050 | −0.117, 0.089 | $F(1, 25) = 0.08$ | .782 | .00 |
| Group | | | | | $F(2, 25) = 0.80$ | .462 | .06 |
| Estradiol × group | | | | | $F(2, 25) = 0.48$ | .623 | .04 |
| ***Broadband, progesterone*** | | | | | | | |
| Progesterone | 31 | +0.040 | 0.025 | −0.011, 0.091 | $F(1, 25) = 2.57$ | .121 | .09 |
| **Group** | | | | | **$F(2, 25) = 3.66$** | **.040*** | **.23** |
| Progesterone × group | | | | | $F(2, 25) = 0.53$ | .592 | .04 |

*Table S17. Results of linear regressions assessing group differences in plasma LSD and the O-H-LSD : LSD ratio. Group data are mean (SD). O-H-LSD = 2-oxo-3-hydroxy-LSD; HC = hormonal contraception; NC = naturally cycling. N = 37 (16 men, 11 NC women, 10 HC women).*

| | **Men** | **NC women** | **HC women** | ***F*** | ***p*** |
|---|---|---|---|---|---|
| ***Plasma LSD, pg/ml*** | 608.1 (366.3) | 632.2 (267.7) | 848.1 (489.5) | | |
| Group | | | | $F(2, 34) = 0.86$ | .433 |
| ***O-H-LSD : LSD ratio*** | 0.25 (0.11) | 0.26 (0.13) | 0.21 (0.13) | | |
| Group | | | | $F(2, 34) = 0.34$ | .712 |

*Table S18. Results of linear regressions assessing estradiol as a predictor of plasma LSD and the O-H-LSD : LSD ratio. O-H-LSD = 2-oxo-3-hydroxy-LSD; CI = confidence interval; HC = hormonal contraception; NC = naturally cycling; $\eta p^2$ = partial eta squared. N = 34 (14 men, 10 NC women, 10 HC women).*

| | ***n*** | ***b*** | **SE** | **95% CI** | ***F*** | ***p*** | $\eta p^2$ |
|---|---|---|---|---|---|---|---|
| ***Plasma LSD*** | | | | | | | |
| Estradiol | 34 | −54.5 | 122.3 | −305.0, 196.0 | $F(1, 28) = 0.20$ | .659 | .01 |
| Group | | | | | $F(2, 28) = 0.33$ | .723 | .02 |
| Estradiol × group | | | | | $F(2, 28) = 0.32$ | .726 | .02 |
| ***O-H-LSD : LSD ratio*** | | | | | | | |
| Estradiol | 34 | +0.051 | 0.055 | −0.062, 0.164 | $F(1, 28) = 0.86$ | .361 | .03 |
| Group | | | | | $F(2, 28) = 0.13$ | .880 | .01 |
| Estradiol × group | | | | | $F(2, 28) = 0.16$ | .853 | .01 |

*Table S19. Results of linear regressions assessing progesterone as a predictor of plasma LSD and the O-H-LSD : LSD ratio. O-H-LSD = 2-oxo-3-hydroxy-LSD; CI = confidence interval; HC = hormonal contraception; NC = naturally cycling; $\eta p^2$ = partial eta squared. N = 34 (14 men, 10 NC women, 10 HC women).*

| | ***n*** | ***b*** | **SE** | **95% CI** | ***F*** | ***p*** | $\eta p^2$ |
|---|---|---|---|---|---|---|---|
| ***Plasma LSD*** | | | | | | | |
| Progesterone | 34 | −186.0 | 121.6 | −435.1, 63.0 | $F(1, 28) = 2.34$ | .137 | .08 |
| **Group** | | | | | $\mathbf{F(2, 28) = 3.61}$ | **.040*** | **.21** |
| Progesterone × group | | | | | $F(2, 28) = 2.17$ | .133 | .13 |
| ***O-H-LSD : LSD ratio*** | | | | | | | |
| Progesterone | 34 | +0.021 | 0.034 | −0.048, 0.090 | $F(1, 28) = 0.39$ | .537 | .01 |
| Group | | | | | $F(2, 28) = 3.09$ | .061 | .18 |
| Progesterone × group | | | | | $F(2, 28) = 2.33$ | .116 | .14 |

*Table S20. Results of linear regressions and linear mixed models assessing group differences with and without adjustment for plasma LSD. Models were refitted in participants with a plasma LSD sample, without and with plasma LSD 8 h after dosing as a covariate. $\Delta|g| = |g|$ adjusted − $|g|$ unadjusted. 5D-ASC = 5-Dimensional Altered States of Consciousness Rating Scale; MEQ = Mystical Experience Questionnaire; CI = confidence interval; g = Hedges' g; HC = hormonal contraception; NC = naturally cycling. N = 37 (16 men, 11 NC women, 10 HC women) for MEQ, 5D-ASC and hourly ratings; N = 32 (13 men, 10 NC women, 9 HC women) for EEG.*

| | **Unadjusted** | | | | **Adjusted for plasma LSD** | | | | |
| --- | --- | --- | --- | --- | --- | --- | --- | --- | --- |
| | **Estimate** | **95% CI** | ***p*** | ***g*** | **Estimate** | **95% CI** | ***p*** | ***g*** | $\Delta\lvert g\rvert$ |
| ***MEQ total*** | | | | | | | | | |
| Group | | | .076 | | | | .081 | | |
| **Women − men** | **+16.3** | **1.5, 31.2** | **.032*** | **.81** | **+16.6** | **1.5, 31.7** | **.032*** | **.82** | **+.01** |
| **NC women − men** | **+17.8** | **2.3, 33.4** | **.026*** | **.83** | **+17.9** | **2.0, 33.8** | **.029*** | **.83** | **.00** |
| HC women − men | +14.8 | −2.7, 32.4 | .096 | .65 | +15.3 | −2.2, 32.9 | .085 | .67 | +.02 |
| HC women − NC women | −3.0 | −17.7, 11.7 | .682 | −.18 | −2.6 | −17.1, 12.0 | .722 | −.16 | −.03 |
| ***5D-ASC total*** | | | | | | | | | |
| **Group** | | | **.045*** | | | | **.014*** | | |
| **Women − men** | **+15.0** | **1.5, 28.5** | **.030*** | **.78** | **+16.1** | **3.2, 29.1** | **.016*** | **.84** | **+.06** |
| NC women − men | +11.6 | −5.1, 28.3 | .168 | .55 | +11.8 | −5.6, 29.1 | .176 | .56 | +.01 |
| **HC women − men** | **+18.4** | **4.1, 32.8** | **.014*** | **.96** | **+20.5** | **7.1, 33.9** | **.004**** | **1.07** | **+.11** |
| HC women − NC women | +6.9 | −8.8, 22.5 | .381 | .38 | +8.7 | −8.2, 25.6 | .303 | .49 | +.10 |
| ***Oceanic Boundlessness*** | | | | | | | | | |
| Group | | | .104 | | | | .075 | | |
| **Women − men** | **+18.2** | **0.0, 36.3** | **.049*** | **.72** | **+19.0** | **0.8, 37.2** | **.041*** | **.76** | **+.03** |
| NC women − men | +15.5 | −5.8, 36.7 | .148 | .55 | +15.6 | −5.9, 37.1 | .150 | .56 | +.01 |
| **HC women − men** | **+20.9** | **1.5, 40.3** | **.036*** | **.79** | **+22.3** | **3.1, 41.5** | **.024*** | **.84** | **+.05** |
| HC women − NC women | +5.4 | −13.1, 23.9 | .555 | .26 | +6.7 | −11.7, 25.1 | .464 | .32 | +.06 |
| ***Vigilance Reduction*** | | | | | | | | | |
| **Group** | | | **.031*** | | | | **.034*** | | |
| **Women − men** | **+20.6** | **4.1, 37.0** | **.016*** | **.85** | **+21.6** | **4.6, 38.6** | **.014*** | **.89** | **+.04** |
| NC women − men | +15.3 | −5.3, 36.0 | .141 | .62 | +15.5 | −6.0, 37.0 | .151 | .62 | +.01 |
| **HC women − men** | **+25.8** | **6.5, 45.2** | **.010*** | **1.11** | **+27.7** | **6.0, 49.3** | **.014*** | **1.19** | **+.08** |
| HC women − NC women | +10.5 | −12.4, 33.3 | .358 | .41 | +12.2 | −14.4, 38.7 | .359 | .47 | +.07 |

| | Unadjusted | | | | Adjusted for plasma LSD | | | | |
|---|---|---|---|---|---|---|---|---|---|
| | **Estimate** | **95% CI** | ***p*** | ***g*** | **Estimate** | **95% CI** | ***p*** | ***g*** | **Δ\|g\|** |
| ***Ego dissolution*** | | | | | | | | | |
| **Group × time** | | | **.017*** | | | | **.017*** | | |
| **Women − men, 1 h** | **+21.8** | **4.3, 39.3** | **.015*** | **.67** | **+21.8** | **4.0, 39.5** | **.017*** | **.67** | **.00** |
| **HC women − men, 1 h** | **+32.5** | **11.3, 53.7** | **.003**** | **.97** | **+32.5** | **10.7, 54.2** | **.004**** | **.97** | **.00** |
| **Women − men, 2 h** | **+27.7** | **10.2, 45.2** | **.002**** | **.70** | **+27.7** | **9.9, 45.4** | **.003**** | **.69** | **.00** |
| **HC women − men, 2 h** | **+33.5** | **12.3, 54.7** | **.002**** | **.82** | **+33.5** | **11.7, 55.2** | **.003**** | **.81** | **.00** |
| **Women − men, 3 h** | **+27.0** | **9.4, 44.6** | **.003**** | **.83** | **+27.0** | **9.1, 44.9** | **.003**** | **.83** | **.00** |
| **HC women − men, 3 h** | **+32.0** | **10.3, 53.7** | **.004**** | **1.01** | **+31.9** | **9.7, 54.2** | **.005**** | **1.01** | **.00** |
| HC women − NC women, 4 h | +20.5 | −2.5, 43.5 | .080 | .57 | +20.5 | −3.0, 43.9 | .087 | .57 | .00 |
| ***Good drug effect*** | | | | | | | | | |
| **Group × time** | | | **.038*** | | | | **.038*** | | |
| Women − men, 2 h | +13.2 | −3.7, 30.0 | .124 | .63 | +12.1 | −4.9, 29.1 | .162 | .58 | −.05 |
| NC women − men, 2 h | +17.6 | −2.3, 37.4 | .082 | .86 | +17.4 | −2.5, 37.2 | .086 | .85 | −.01 |
| ***EEG broadband*** | | | | | | | | | |
| Group | | | .054 | | | | .138 | | |
| Women − men | −0.077 | −0.163, 0.009 | .079 | −.63 | −0.075 | −0.172, 0.022 | .123 | −.62 | −.01 |
| **HC women − men** | **−0.131** | **−0.239, −0.023** | **.019*** | **−1.11** | −0.128 | −0.258, 0.001 | .052 | −1.08 | **−.02** |
| HC women − NC women | −0.108 | −0.222, 0.005 | .061 | −.91 | −0.106 | −0.236, 0.024 | .106 | −.89 | −.02 |
| ***EEG theta*** | | | | | | | | | |
| HC women − men | −0.158 | −0.345, 0.029 | .094 | −.79 | −0.147 | −0.371, 0.078 | .191 | −.74 | −.06 |
| ***EEG beta*** | | | | | | | | | |
| HC women − men | −0.104 | −0.210, 0.002 | .054 | −.86 | −0.100 | −0.230, 0.031 | .129 | −.82 | −.04 |
| **HC women − NC women** | **−0.113** | **−0.213, −0.013** | **.028*** | **−1.09** | −0.109 | −0.227, 0.009 | .069 | −1.05 | **−.04** |

*Table S21. Results of linear regressions and linear mixed models assessing group differences with and without adjustment for body weight. $\Delta|g|$ = $|g|$ adjusted − $|g|$ unadjusted. 5D-ASC = 5-Dimensional Altered States of Consciousness Rating Scale; MEQ = Mystical Experience Questionnaire; CI = confidence interval; g = Hedges' g; HC = hormonal contraception; NC = naturally cycling. N = 43 (20 men, 11 NC women, 12 HC women) for MEQ, 5D-ASC and hourly ratings; N = 35 (15 men, 10 NC women, 10 HC women) for EEG.*

| | **Unadjusted** | | | | **Adjusted for body weight** | | | | |
|---|---|---|---|---|---|---|---|---|---|
| | **Estimate** | **95% CI** | ***p*** | ***g*** | **Estimate** | **95% CI** | ***p*** | ***g*** | **$\Delta\lvert g\rvert$** |
| ***MEQ total*** | | | | | | | | | |
| **Group** | | | **.027*** | | | | **.048*** | | |
| **Women − men** | **+16.5** | **3.8, 29.3** | **.012*** | **.83** | **+17.7** | **3.3, 32.1** | **.017*** | **.89** | **+.06** |
| **NC women − men** | **+18.9** | **5.2, 32.7** | **.008**** | **.91** | **+20.2** | **3.9, 36.6** | **.016*** | **.97** | **+.06** |
| HC women − men | +14.2 | −1.1, 29.4 | .068 | .65 | +15.2 | −0.7, 31.2 | .061 | .70 | +.05 |
| HC women − NC women | −4.8 | −18.7, 9.1 | .491 | −.29 | −5.0 | −19.5, 9.4 | .486 | −.30 | +.01 |
| ***5D-ASC total*** | | | | | | | | | |
| **Group** | | | **.022*** | | | | .296 | | |
| **Women − men** | **+13.8** | **1.9, 25.7** | **.024*** | **.74** | +6.1 | −12.4, 24.6 | .508 | .33 | **−.41** |
| NC women − men | +10.2 | −5.5, 25.8 | .197 | .50 | +1.7 | −20.9, 24.3 | .882 | .08 | −.42 |
| **HC women − men** | **+17.4** | **5.3, 29.5** | **.006**** | **.95** | +10.5 | −6.8, 27.9 | .227 | .58 | **−.37** |
| HC women − NC women | +7.2 | −7.5, 21.9 | .327 | .43 | +8.9 | −7.3, 25.0 | .273 | .52 | +.09 |
| ***Oceanic Boundlessness*** | | | | | | | | | |
| **Group** | | | **.037*** | | | | .255 | | |
| **Women − men** | **+19.0** | **3.3, 34.7** | **.019*** | **.78** | +11.2 | −12.4, 34.8 | .342 | .46 | **−.32** |
| NC women − men | +16.4 | −3.0, 35.8 | .095 | .61 | +7.8 | −22.5, 38.1 | .606 | .29 | −.32 |
| **HC women − men** | **+21.6** | **5.2, 38.0** | **.011*** | **.86** | +14.7 | −5.5, 34.8 | .150 | .58 | **−.28** |
| HC women − NC women | +5.2 | −12.3, 22.7 | .552 | .26 | +6.9 | −13.9, 27.6 | .507 | .34 | +.08 |
| ***Vigilance Reduction*** | | | | | | | | | |
| **Group** | | | **.007**** | | | | .182 | | |
| **Women − men** | **+20.5** | **6.2, 34.8** | **.006**** | **.89** | +13.3 | −8.1, 34.7 | .216 | .58 | **−.31** |
| NC women − men | +14.1 | −5.2, 33.4 | .148 | .61 | +6.1 | −17.8, 30.0 | .610 | .26 | −.35 |
| **HC women − men** | **+27.0** | **10.6, 43.3** | **.002**** | **1.26** | +20.5 | −3.2, 44.3 | .088 | .96 | **−.30** |
| HC women − NC women | +12.9 | −8.6, 34.4 | .233 | .51 | +14.5 | −6.5, 35.4 | .170 | .58 | +.07 |

| | **Unadjusted** | | | | **Adjusted for body weight** | | | | |
|---|---|---|---|---|---|---|---|---|---|
| | **Estimate** | **95% CI** | ***p*** | ***g*** | **Estimate** | **95% CI** | ***p*** | ***g*** | **Δ\|g\|** |
| ***Ego dissolution*** | | | | | | | | | |
| **Group × time** | | | **.006**** | | | | **.006**** | | |
| **Women − men, 1 h** | **+21.6** | **5.2, 38.0** | **.010*** | **.70** | **+21.4** | **1.2, 41.6** | **.038*** | **.70** | **−.01** |
| **HC women − men, 1 h** | **+32.2** | **12.7, 51.8** | **.001**** | **1.05** | **+32.1** | **9.8, 54.4** | **.005**** | **1.05** | **.00** |
| **Women − men, 2 h** | **+20.7** | **4.3, 37.1** | **.014*** | **.52** | **+20.5** | **0.3, 40.8** | **.047*** | **.52** | **.00** |
| **HC women − men, 2 h** | **+27.2** | **7.7, 46.8** | **.007**** | **.68** | **+27.1** | **4.8, 49.4** | **.018*** | **.67** | **.00** |
| **Women − men, 3 h** | **+19.9** | **3.4, 36.4** | **.018*** | **.59** | +19.8 | −0.5, 40.1 | .056 | .59 | **.00** |
| **HC women − men, 3 h** | **+26.5** | **6.5, 46.4** | **.010**** | **.80** | **+26.3** | **3.7, 48.9** | **.023*** | **.79** | **.00** |
| **HC women − NC women, 4 h** | **+23.8** | **1.4, 46.1** | **.038*** | **.66** | **+23.8** | **1.1, 46.4** | **.040*** | **.66** | **.00** |
| ***Good drug effect*** | | | | | | | | | |
| **Group × time** | | | **.040*** | | | | **.040*** | | |
| **Women − men, 2 h** | **+17.2** | **1.2, 33.2** | **.035*** | **.74** | +10.3 | −9.4, 29.9 | .302 | .44 | **−.30** |
| **NC women − men, 2 h** | **+21.1** | **1.5, 40.8** | **.035*** | **.87** | +13.4 | −9.9, 36.7 | .256 | .55 | **−.32** |
| ***EEG broadband*** | | | | | | | | | |
| **Group** | | | **.024*** | | | | **.047*** | | |
| **Women − men** | **−0.082** | **−0.163, −0.0004** | **.049*** | **−.68** | −0.077 | −0.193, 0.040 | .189 | −.64 | **−.04** |
| **HC women − men** | **−0.137** | **−0.235, −0.038** | **.008**** | **−1.17** | **−0.132** | **−0.255, −0.009** | **.036*** | **−1.13** | **−.04** |
| **HC women − NC women** | **−0.110** | **−0.216, −0.003** | **.043*** | **−.95** | **−0.111** | **−0.222, −0.0004** | **.049*** | **−.96** | **+.01** |
| ***EEG theta*** | | | | | | | | | |
| **HC women − men** | **−0.182** | **−0.348, −0.016** | **.033*** | **−.96** | −0.121 | −0.348, 0.107 | .287 | −.64 | **−.32** |
| ***EEG beta*** | | | | | | | | | |
| **HC women − men** | **−0.106** | **−0.204, −0.007** | **.036*** | **−.86** | −0.106 | −0.240, 0.029 | .118 | −.86 | **.00** |
| **HC women − NC women** | **−0.111** | **−0.204, −0.018** | **.020*** | **−1.10** | **−0.111** | **−0.203, −0.019** | **.020*** | **−1.10** | **.00** |

*Table S22. Results of linear regressions assessing hormone associations with and without adjustment for body weight. Δ|effect size| = |effect size| adjusted − |effect size| unadjusted. 5D-ASC = 5-Dimensional Altered States of Consciousness Rating Scale; MEQ = Mystical Experience Questionnaire; CI = confidence interval; r = partial correlation; $\eta p^2$ = partial eta squared; HC = hormonal contraception; NC = naturally cycling. N = 39 (17 men, 10 NC women, 12 HC women) for MEQ and 5D-ASC; N = 37 (16 men, 10 NC women, 11 HC women) for good drug effect.*

| | **Unadjusted** | | | | **Adjusted for body weight** | | | | |
|---|---|---|---|---|---|---|---|---|---|
| | ***b*** | **95% CI** | ***p*** | **Effect size** | ***b*** | **95% CI** | ***p*** | **Effect size** | **Δ\|effect size\|** |
| ***MEQ total, estradiol*** | | | | | | | | | |
| **Estradiol** | **+21.4** | **9.6, 33.2** | **<.001***** | **$\eta p^2$ = .29** | **+21.6** | **9.3, 34.0** | **.001**** | **$\eta p^2$ = .28** | **−.01** |
| **Group** | | | **.004**** | **$\eta p^2$ = .29** | | | **.004**** | **$\eta p^2$ = .29** | **.00** |
| **Estradiol × group** | | | **.003**** | **$\eta p^2$ = .30** | | | **.003**** | **$\eta p^2$ = .30** | **.00** |
| **Men** | **+48.8** | **17.0, 80.5** | **.004**** | **r = .48** | **+48.6** | **15.4, 81.9** | **.005**** | **r = .47** | **−.01** |
| **NC women** | **+16.7** | **2.4, 31.0** | **.024*** | **r = .38** | **+17.8** | **3.7, 31.9** | **.015*** | **r = .41** | **+.03** |
| HC women | −1.2 | −8.3, 5.8 | .720 | r = −.06 | −1.5 | −8.3, 5.3 | .651 | r = −.08 | +.02 |
| ***MEQ total, progesterone*** | | | | | | | | | |
| **Progesterone** | **+7.5** | **0.5, 14.5** | **.036*** | **$\eta p^2$ = .13** | **+7.9** | **0.3, 15.6** | **.043*** | **$\eta p^2$ = .12** | **.00** |
| Group | | | .543 | $\eta p^2$ = .04 | | | .421 | $\eta p^2$ = .05 | +.02 |
| Progesterone × group | | | .085 | $\eta p^2$ = .14 | | | .155 | $\eta p^2$ = .11 | −.03 |
| ***5D-ASC total, estradiol*** | | | | | | | | | |
| **Estradiol** | **+22.5** | **6.8, 38.1** | **.006**** | **$\eta p^2$ = .20** | **+22.1** | **5.9, 38.2** | **.009**** | **$\eta p^2$ = .19** | **−.01** |
| **Group** | | | **.018*** | **$\eta p^2$ = .22** | | | **.036*** | **$\eta p^2$ = .19** | **−.03** |
| **Estradiol × group** | | | **.030*** | **$\eta p^2$ = .19** | | | .051 | $\eta p^2$ = .17 | **−.02** |
| **Men** | **+38.3** | **4.9, 71.7** | **.026*** | **r = .38** | **+38.5** | **2.7, 74.3** | **.036*** | **r = .36** | **−.02** |
| NC women | +28.3 | −4.6, 61.1 | .089 | r = .29 | +26.4 | −5.4, 58.1 | .100 | r = .29 | .00 |
| HC women | +0.9 | −3.7, 5.4 | .705 | r = .07 | +1.3 | −4.0, 6.6 | .616 | r = .09 | +.02 |
| ***5D-ASC total, progesterone*** | | | | | | | | | |
| **Progesterone** | **+9.9** | **3.8, 15.9** | **.002**** | **$\eta p^2$ = .25** | **+9.5** | **3.3, 15.6** | **.004**** | **$\eta p^2$ = .23** | **−.02** |
| Group | | | .071 | $\eta p^2$ = .15 | | | .269 | $\eta p^2$ = .08 | −.07 |
| Progesterone × group | | | .056 | $\eta p^2$ = .16 | | | .052 | $\eta p^2$ = .17 | +.01 |
| ***Oceanic Boundlessness, estradiol*** | | | | | | | | | |
| **Estradiol** | **+32.1** | **9.8, 54.3** | **.006**** | **$\eta p^2$ = .21** | **+31.7** | **8.6, 54.7** | **.009**** | **$\eta p^2$ = .20** | **−.01** |
| **Group** | | | **.012*** | **$\eta p^2$ = .24** | | | **.021*** | **$\eta p^2$ = .22** | **−.02** |
| **Estradiol × group** | | | **.016*** | **$\eta p^2$ = .22** | | | **.026*** | **$\eta p^2$ = .20** | **−.02** |
| **Men** | **+67.0** | **17.4, 116.6** | **.010**** | **r = .43** | **+67.2** | **14.1, 120.3** | **.015*** | **r = .41** | **−.02** |
| NC women | +30.1 | −14.0, 74.3 | .174 | r = .23 | +28.4 | −13.7, 70.4 | .179 | r = .24 | .00 |
| HC women | −1.0 | −8.8, 6.8 | .800 | r = −.04 | −0.5 | −9.1, 8.1 | .901 | r = −.02 | −.02 |

| | Unadjusted | | | | Adjusted for body weight | | | | |
|---|---|---|---|---|---|---|---|---|---|
| | ***b*** | **95% CI** | ***p*** | **Effect size** | ***b*** | **95% CI** | ***p*** | **Effect size** | **Δ\|effect size\|** |
| ***Oceanic Boundlessness, progesterone*** | | | | | | | | | |
| **Progesterone** | **+11.4** | **3.4, 19.3** | **.006**** | **$\eta p^2$ = .21** | **+11.0** | **2.8, 19.3** | **.011*** | **$\eta p^2$ = .19** | **−.02** |
| Group | | | .275 | $\eta p^2$ = .08 | | | .326 | $\eta p^2$ = .07 | −.01 |
| Progesterone × group | | | .091 | $\eta p^2$ = .14 | | | .118 | $\eta p^2$ = .12 | −.01 |
| ***Anxious Ego Dissolution, progesterone*** | | | | | | | | | |
| **Progesterone** | **+10.7** | **2.7, 18.7** | **.010*** | **$\eta p^2$ = .18** | **+10.7** | **2.5, 18.8** | **.012*** | **$\eta p^2$ = .18** | **.00** |
| Group | | | .255 | $\eta p^2$ = .08 | | | .288 | $\eta p^2$ = .07 | .00 |
| Progesterone × group | | | .366 | $\eta p^2$ = .06 | | | .378 | $\eta p^2$ = .06 | .00 |
| ***Visionary Restructuralization, estradiol*** | | | | | | | | | |
| **Estradiol** | **+30.6** | **9.5, 51.7** | **.006**** | **$\eta p^2$ = .21** | **+29.8** | **8.0, 51.7** | **.009**** | **$\eta p^2$ = .19** | **−.01** |
| **Group** | | | **.035*** | **$\eta p^2$ = .18** | | | .067 | $\eta p^2$ = .16 | **−.03** |
| **Estradiol × group** | | | **.043*** | **$\eta p^2$ = .17** | | | .076 | $\eta p^2$ = .15 | **−.02** |
| **Men** | **+55.0** | **8.1, 101.9** | **.023*** | **r = .38** | **+55.4** | **3.3, 107.6** | **.038*** | **r = .36** | **−.03** |
| NC women | +33.8 | −8.0, 75.6 | .110 | r = .27 | +30.1 | −7.4, 67.6 | .111 | r = .28 | .00 |
| HC women | +3.0 | −5.1, 11.0 | .460 | r = .13 | +3.9 | −5.5, 13.2 | .406 | r = .15 | +.02 |
| ***Visionary Restructuralization, progesterone*** | | | | | | | | | |
| **Progesterone** | **+9.9** | **0.3, 19.5** | **.044*** | **$\eta p^2$ = .12** | +9.1 | −0.6, 18.8 | .066 | $\eta p^2$ = .10 | **−.02** |
| Group | | | .650 | $\eta p^2$ = .03 | | | .712 | $\eta p^2$ = .02 | .00 |
| Progesterone × group | | | .155 | $\eta p^2$ = .11 | | | .130 | $\eta p^2$ = .12 | +.01 |
| ***Auditory Alterations, estradiol*** | | | | | | | | | |
| **Estradiol** | **+20.3** | **5.5, 35.2** | **.009**** | **$\eta p^2$ = .19** | **+20.0** | **4.4, 35.6** | **.014*** | **$\eta p^2$ = .17** | **−.02** |
| **Group** | | | **.026*** | **$\eta p^2$ = .20** | | | .062 | $\eta p^2$ = .16 | **−.04** |
| Estradiol × group | | | .050 | $\eta p^2$ = .17 | | | .091 | $\eta p^2$ = .14 | −.03 |
| ***Auditory Alterations, progesterone*** | | | | | | | | | |
| **Progesterone** | **+10.4** | **0.1, 20.8** | **.047*** | **$\eta p^2$ = .11** | +10.0 | −0.4, 20.4 | .058 | $\eta p^2$ = .11 | **−.01** |
| Group | | | .721 | $\eta p^2$ = .02 | | | .839 | $\eta p^2$ = .01 | −.01 |
| Progesterone × group | | | .250 | $\eta p^2$ = .08 | | | .255 | $\eta p^2$ = .08 | .00 |
| ***Good drug effect, estradiol*** | | | | | | | | | |
| **Estradiol** | **+103.8** | **2.1, 205.5** | **.046*** | **$\eta p^2$ = .12** | **+100.9** | **1.7, 200.1** | **.046*** | **$\eta p^2$ = .13** | **.00** |
| Group | | | .066 | $\eta p^2$ = .16 | | | .084 | $\eta p^2$ = .15 | −.01 |
| Estradiol × group | | | .058 | $\eta p^2$ = .17 | | | .064 | $\eta p^2$ = .17 | .00 |

### Supplementary Figures

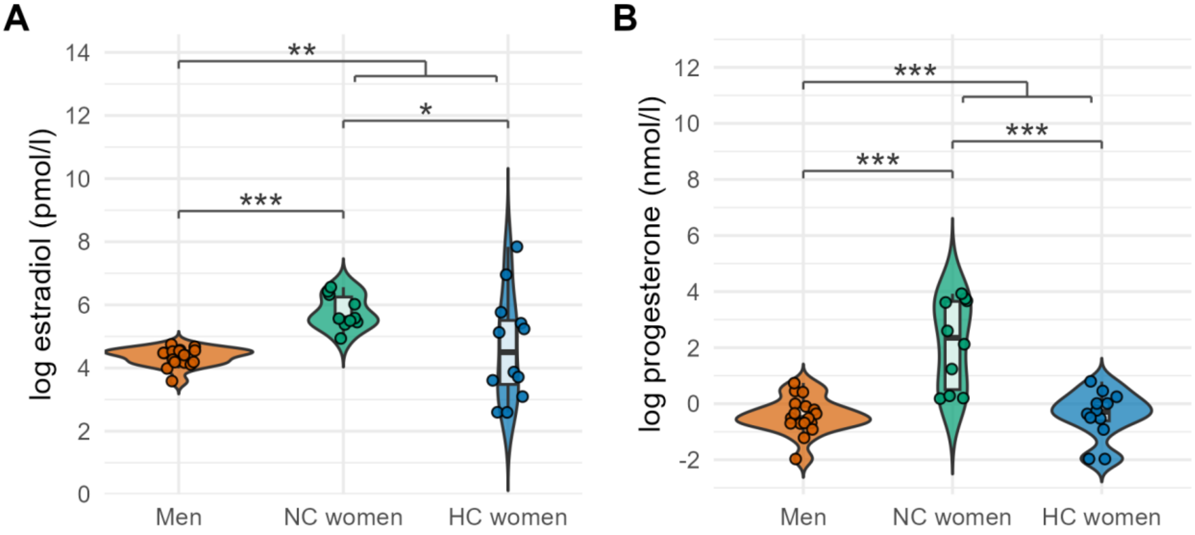


*Figure S1. Serum estradiol and progesterone by group. Estradiol (A) and progesterone (B) were measured before dosing and are shown on a log scale. Boxes show the median and interquartile range. Brackets show significant post-hoc contrasts. HC = hormonal contraception; NC = naturally cycling. $N = 39$ (17 men, 10 NC women, 12 HC women). *$p < .05$, **$p < .01$, ***$p < .001$.*

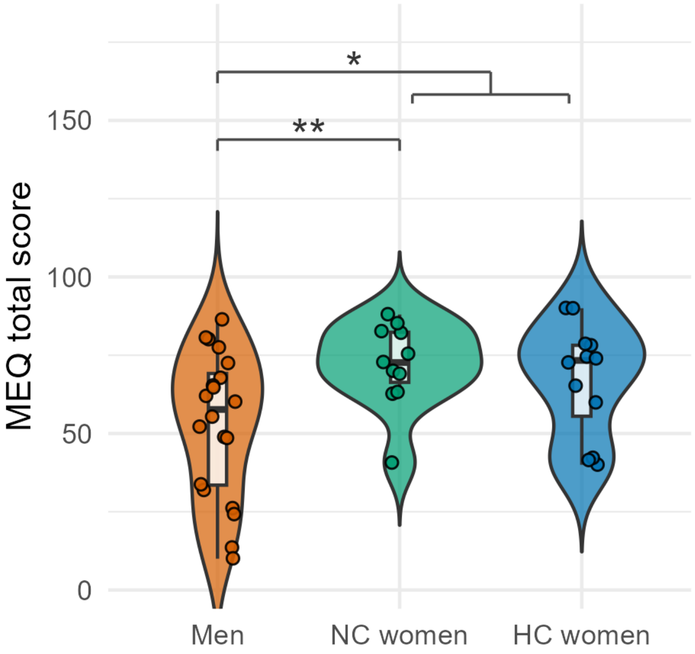


*Figure S2. Group differences in MEQ total scores. Boxes show the median and interquartile range. Brackets show significant post-hoc contrasts. MEQ = Mystical Experience Questionnaire; HC = hormonal contraception; NC = naturally cycling. N = 43 (20 men, 11 NC women, 12 HC women).* *$p < .05$, **$p < .01$, ***$p < .001$.

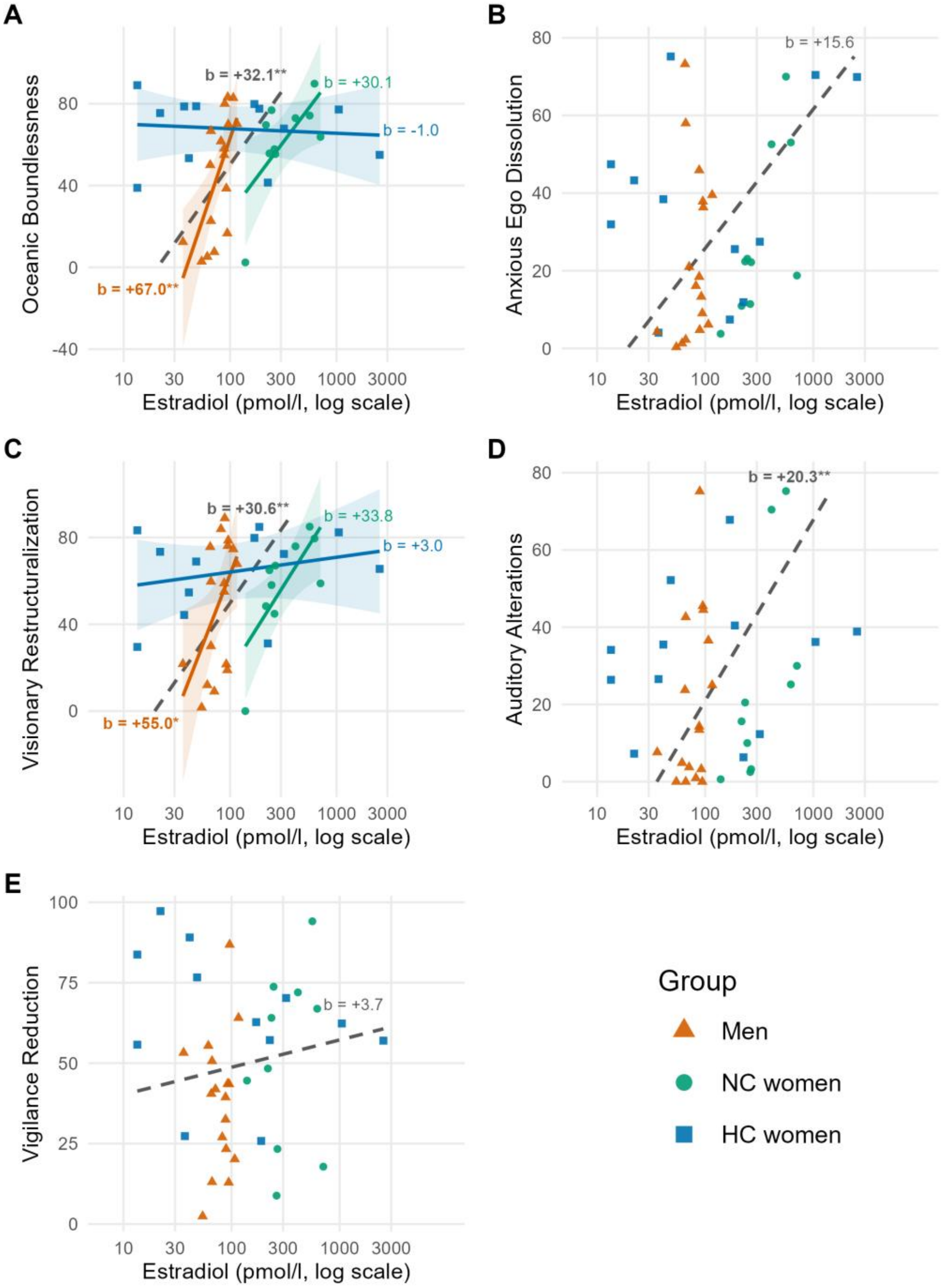


*Figure S3. Relationship between estradiol and 5D-ASC subscale scores. Panels show Oceanic Boundlessness (A), Anxious Ego Dissolution (B), Visionary Restructuralization (C), Auditory Alterations (D) and Vigilance Reduction (E). Serum estradiol was measured before dosing and is shown on a log scale. The dashed line shows the main effect of estradiol with its slope (b). Where the estradiol × group interaction was significant, lines show linear fits within each group with 95% confidence bands, and labels show within-group slopes of estradiol (b). 5D-ASC = 5-Dimensional Altered States of Consciousness Rating Scale; HC = hormonal contraception; NC = naturally cycling. N = 39 (17 men, 10 NC women, 12 HC women).* *$p < .05$, **$p < .01$, ***$p < .001$.

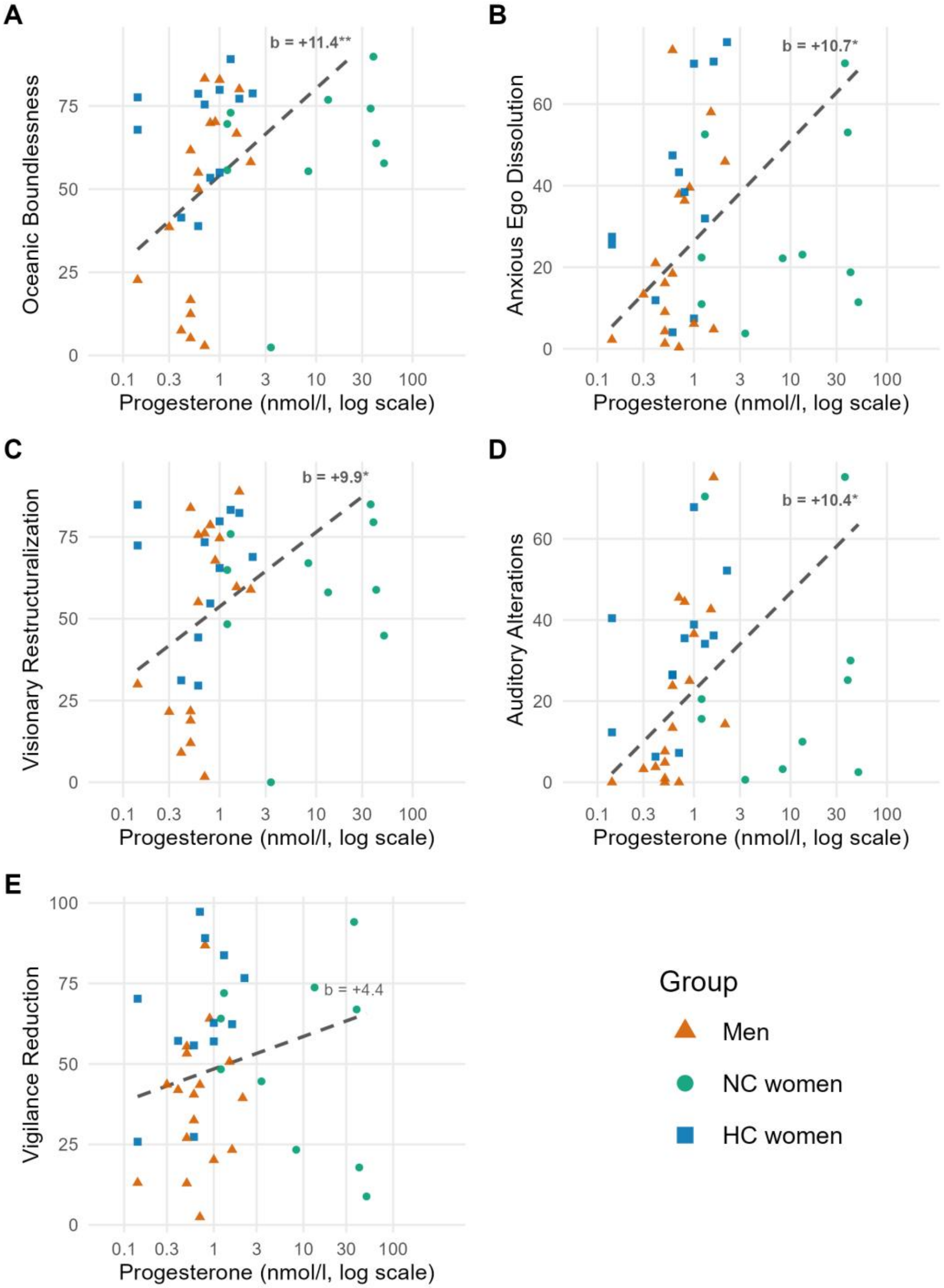


*Figure S4. Relationship between progesterone and 5D-ASC subscale scores. Panels show Oceanic Boundlessness (A), Anxious Ego Dissolution (B), Visionary Restructuralization (C), Auditory Alterations (D) and Vigilance Reduction (E). Serum progesterone was measured before dosing and is shown on a log scale. The dashed line shows the main effect of progesterone with its slope (b). 5D-ASC = 5-Dimensional Altered States of Consciousness Rating Scale; HC = hormonal contraception; NC = naturally cycling. $N = 39$ (17 men, 10 NC women, 12 HC women).* *$p < .05$, **$p < .01$, ***$p < .001$.

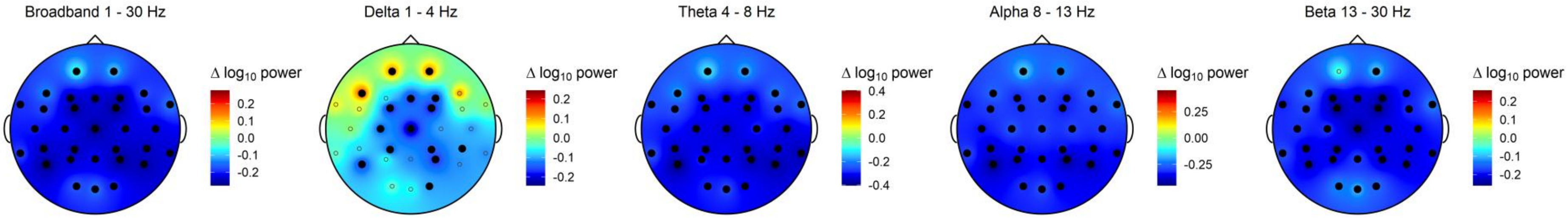


*Figure S5. Scalp distribution of the effect of LSD on oscillatory power. Maps show the mean LSD − placebo difference in oscillatory (1/f-removed) log10 power at each of the 32 electrodes, for broadband power and the delta, theta, alpha and beta bands. Blue indicates lower power under LSD. Filled markers show electrodes with $p < .05$ after Benjamini–Hochberg correction across the 128 electrode-by-band tests for the four bands and, separately, across the 32 electrodes for broadband power; open markers did not survive correction. $N = 35$.*

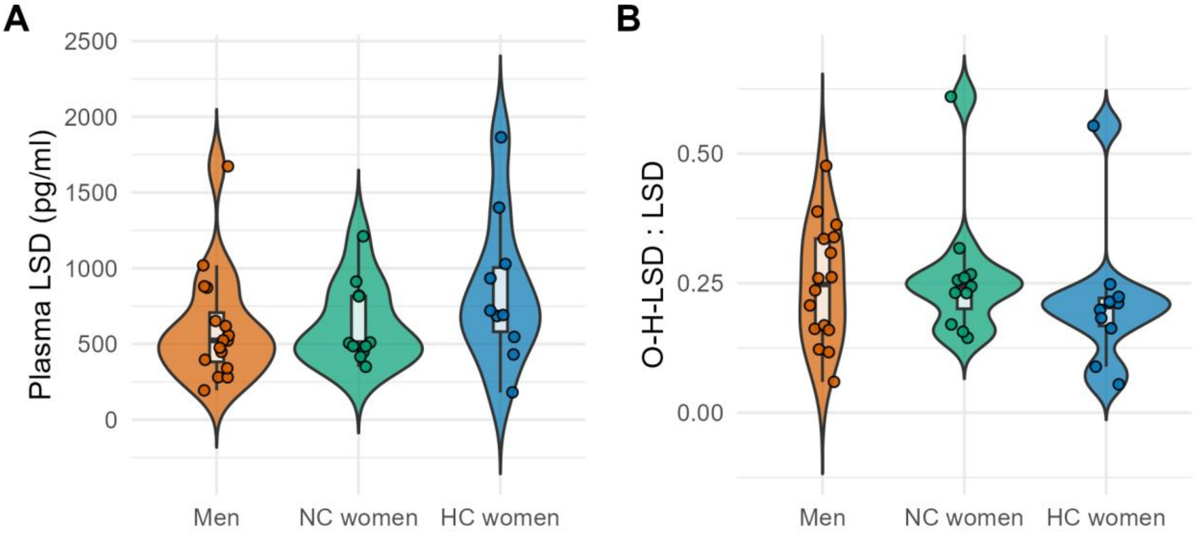


*Figure S6. Plasma LSD and the O-H-LSD : LSD ratio by group. Plasma LSD (A) and the O-H-LSD : LSD ratio (B) were similar 8 h after dosing in men, NC women and HC women. Boxes show the median and interquartile range. O-H-LSD = 2-oxo-3-hydroxy-LSD; HC = hormonal contraception; NC = naturally cycling. N = 37 (16 men, 11 NC women, 10 HC women).*
